# A Periplasmic Redox Shift during the Developmental Cycle of the Gram-Negative Bacterium *Chlamydia trachomatis*

**DOI:** 10.64898/2026.12.03.771298

**Authors:** Abigail R. Swoboda, Jonathan D. Brooks, Kaitlynn Cantrell, Ligyeom Ha, Emma Swoboda, Sean L. Taylor, Derek J. Fisher, Scot P. Ouellette

## Abstract

Gram-negative bacteria are characterized by a didermic membrane structure enclosing a peptidoglycan (PG) sacculus within the periplasm. The periplasm is considered an oxidizing environment due, in part, to the cysteine crosslinking activity of dithiol oxidoreductase systems such as DsbA/B, which are commonly constitutively expressed. *Chlamydia trachomatis* is a developmentally-regulated Gram-negative bacterium that lacks a PG sacculus and only expresses DsbA/B late in its developmental cycle when it transitions to an infectious form, termed an elementary body (EB). Because of this, we hypothesized that the periplasm of the non-infectious form, termed a reticulate body (RB), is uniquely reducing until DsbA/B are expressed. To test this, we altered DsbA/B levels *in vivo*, finding that overexpression of the *dsbAB* operon caused severe morphological defects and halted development. By measuring fluorescence of a periplasmic, oxidation-sensitive GFP, we found that GFP fluorescence was high in RBs and low in EBs. Furthermore, the periplasmic GFP fluorescence did not colocalize with RNA-FISH labeled *hctB*, an EB-specific factor, or *dsbA* transcripts. To understand the impacts of this periplasmic redox shift, we investigated the activity of the periplasmic localized tail-specific protease, Tsp, from *C. trachomatis* under reducing and oxidizing conditions. We compared wild-type and cysteine-free isoforms of Tsp and observed that oxidizing conditions impaired the activity and stability of wild-type but not cysteine-free Tsp. Overall, these data point to a periplasmic redox shift as critical for the reorganization of the RB to the EB, shedding light on a mechanism of secondary differentiation that had not been previously appreciated.

**Importance:** Model Gram-negative bacterial species like *Escherichia coli* and *Pseudomonas aeruginosa* possess both inner and outer membranes separated by a periplasmic space containing a peptidoglycan sacculus. The periplasm is considered an oxidizing environment due to the action of disulfide oxidoreductases that are constitutively expressed. Unlike these model bacteria, *Chlamydia trachomatis* expresses disulfide oxidoreductases at late timepoints during its biphasic developmental cycle when it is transitioning from a non-infectious, replicating form, the RB, to its infectious, non-dividing form, the EB. Here, we show evidence that the periplasm of the RB is reducing and becomes oxidizing as EBs are formed. We further show that this has practical implications on protein function. Overall, our data demonstrate that, unlike model bacteria, the chlamydial periplasm is reducing.

## Introduction

Gram-negative bacteria possess two membranes separated by a periplasmic space typically housing a peptidoglycan (PG) sacculus. The periplasmic sacculus provides shape and rigidity to the bacterium while also serving as a physical barrier. The periplasm arguably provides another barrier function in terms of its oxidizing state, which is mediated by the action of DsbA, a dithiol oxidoreductase. Using its redox active CxxC motif, oxidized DsbA introduces a disulfide bond into an unfolded substrate. In *Escherichia coli*, the reduced DsbA is then acted upon by the membrane-embedded DsbB to restore its redox potential to continue oxidizing substrates (1, 2). *E. coli dsbA* is chromosomally-organized in an operon with *dsbB*, and both genes are constitutively expressed (3). The action of DsbA ensures proper folding of cysteine-containing periplasmic proteins. However, the oxidizing periplasm can also have negative impacts on protein folding as exemplified by GFP, which fails to fluoresce in the periplasm (4).

*Chlamydia trachomatis* (Ctr) is a Gram-negative obligate intracellular human pathogen that possesses a number of unique features. Among these is the lack of a PG sacculus as PG is transiently synthesized in the division septum as part of an FtsZ-less polarized division mechanism (5). Because of this, the physical organization of the periplasmic space in *Chlamydia* remains unknown. Another unique feature is its biphasic developmental cycle where it differentiates between two distinct forms (6). The infectious, non-dividing form is called the elementary body (EB) whereas the non-infectious, replicative form is called the reticulate body (RB). An intermediate body (IB) is a transitional form as the RB condenses into an EB. Once an EB attaches to and enters the host cell, it is contained in a membrane-bound vesicle called an inclusion (7–10). Immediately thereafter, the EB differentiates to an RB, which is known as primary differentiation. Ctr development is closely linked to temporal gene regulation (11, 12). For instance, genes involved in attachment, entry, inclusion establishment, and primary differentiation are expressed from 0-8 hours post infection (hpi) and are broadly known as early-cycle genes. Once the initial RB is generated, it undergoes several rounds of polarized cell division (5, 13–18). At the same time, mid-cycle genes important for Ctr growth and replication peak in transcription at ∼16 hpi. Starting around 16 hpi, RBs asynchronously begin to differentiate to EBs through a process termed secondary differentiation, which closely matches the increase in transcription of late-cycle genes (19, 20). At around 48 hpi for Ctr serovar L2, EBs that have accumulated in the inclusion will be released via inclusion extrusion or host cell lysis to infect surrounding cells (21).

Signals that drive secondary differentiation to generate EBs have recently been characterized (22). Among these is the relative redox state of Ctr (23). We demonstrated that altering the redox state of *Chlamydia* by manipulating the expression levels of the primary cytoplasmic antioxidant enzyme, AhpC, impacted secondary differentiation in predictable ways. Prematurely generating an oxidizing environment by reducing *ahpC* expression caused earlier secondary differentiation whereas overexpressing AhpC to maintain a reducing environment delayed this process. However, we did not explore impacts of redox changes on the periplasm. This is of particular interest because one component requiring remodeling during differentiation is the chlamydial outer membrane complex (COMC), which is comprised of various cysteine-rich proteins including components of the type III secretion system, polymorphic membrane proteins (Pmps), the chlamydial major outer membrane protein (MOMP), outer membrane complex proteins (OmcA and OmcB), and other proteins (24–30). COMC proteins in the RB must become crosslinked on their cysteine residues as secondary differentiation occurs to generate the distinctly rigid and durable outer membrane of the EB that is necessary for resisting the extracellular environment and infecting a host cell (6, 26, 31–35). In addition to proteins comprising the COMC, *Chlamydia* possesses a number of periplasmic proteins that are enriched in cysteines compared to non-chlamydial orthologs. Like proteins in the COMC, we hypothesize that the redox status of the periplasm is crucial for regulating function and stability of these proteins. More specifically, the periplasmic localized <u>T</u>ail <u>s</u>pecific <u>p</u>rotease, Tsp, is essential for the formation of infectious EBs and contains cysteine residues not present in other orthologs (36, 37). Despite the plethora of evidence supporting oxidation as crucial to the formation of the EB, the factors that drive these molecular changes and how these changes impact protein function remain unclear.

Given the known changes in COMC redox state over the course of the chlamydial developmental cycle, we hypothesized that the periplasm of the RB is reducing and that a critical aspect of secondary differentiation is the oxidation of this space. To test this, we explored whether the DsbA/B system impacts chlamydial redox conditions and development and how the presence of cysteine residues affects the activity of Tsp under oxidizing conditions. Ctr encodes periplasmic disulfide bond (Dsb) enzymes including DsbA, DsbB, DsbD, DsbH, and DsbJ. DsbA (sometimes annotated as DsbG) and DsbB have been characterized as a redox pair in many Gram-negative organisms including *Chlamydia* (26, 38–41). Unlike *E. coli* and other Gram-negative bacteria, chlamydial DsbA is more cysteine-rich and is embedded in the inner membrane (42). Furthermore, while *dsbA* and *dsbB* are constitutively expressed in model organisms, in *Chlamydia*, these genes are transcribed as late-cycle genes (11), consistent with a function in secondary differentiation. As a potential driver of oxidation in the periplasm, we explored effects of altering *dsbAB* expression and expressed GFP (oxidation-sensitive) in the periplasm to measure its fluorescence in RBs versus EBs. Additional studies used RNA-FISH to label *hctB*, an EB-specific marker, and *dsbA* transcripts for microscopy in combination with GFP fluorescence to evaluate our hypothesis. Supporting redox regulation of proteins in the periplasm, Tsp cysteine residues were not required for protease activity but were important for inactivating enzyme activity under oxidizing conditions *in vitro*. Our results support that the Gram-negative RB periplasm is a reducing environment that undergoes a redox shift when differentiating to the EB and that this has practical implications on the function of proteins critical for secondary differentiation.

## Results

### Periplasmic GFP fluorescence is greater in RBs than EBs

We sought to address a gap in the field by investigating the redox status of the chlamydial periplasm. Prior research from our lab has demonstrated the importance of a redox trigger during secondary differentiation, where the reducing environment of the RB cytoplasm shifts to an oxidizing one (23). Thus, we hypothesized that a similar redox shift may occur within the periplasmic space during secondary differentiation. To this end, we designed a chlamydial shuttle vector, pBOMBLmC, based on the standard pBOMBL plasmid design with a constitutively expressed cytosolic mCherry fluorescent protein encoded on the plasmid backbone (43). Using this vector, we fused a signal sequence (SS) from the previously characterized (36, 44) <u>T</u>ail <u>s</u>pecific <u>p</u>rotease (Tsp) to GFP (SS_GFP) downstream of the anhydrotetracycline (aTc)-inducible promoter (Fig. 1A). As controls, we included constructs with a chlamydial SsrA-tagged GFP (GFP_VAA_), which can be recognized and degraded by the ClpXP protease, or a mutated SsrA-tagged GFP (GFP_VDD_), which is resistant to ClpXP degradation (45), to observe how the patterns of cytoplasmic GFP fluorescence align or not with periplasmic GFP fluorescence.

**Figure 1:**
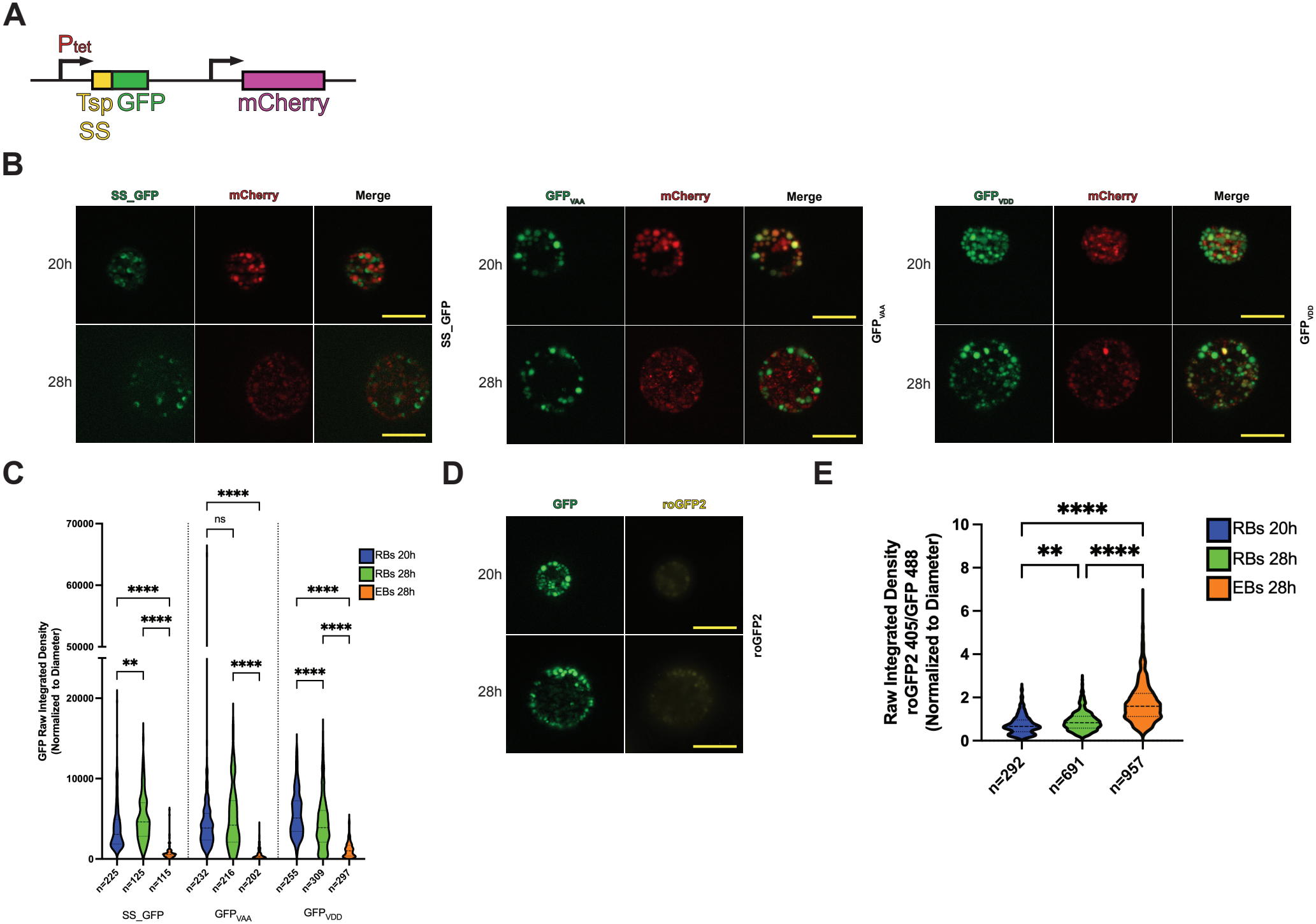
Periplasmic GFP fluorescence is greater in RBs over EBs. (A) Plasmid schematic of the *tet* promoter (P_tet_ in red) controlling expression of the Tsp signal sequence (SS in yellow) fused to Green Fluorescent Protein (GFP in green). Constitutively expressed mCherry (pink) is shown on the plasmid backbone. (B) Representative images of the SS_GFP, GFP_VAA, and GFP_VDD strains induced at 16 hpi with 20 nM anhydrotetracycline (aTc) and imaged live at 20 and 28 hpi. GFP is shown in green and mCherry is shown in red. Scale bars = 10 µm. Images were captured using a Zeiss AxioImager Z.2 with Apotome2 at x100 magnification. (C) Quantification of GFP Raw Integrated Density normalized to organism diameter. ****, *P<*0.0001; **, *P*<0.01; ns, not significant by ordinary one-way ANOVA. Organisms in inclusions from each sample were measured across three biological replicates. Numbers on the x-axis represent how many organisms were quantified per condition. (D) Representative image of the roGFP2 strain at 20 and 28 hpi. GFP is shown in green and roGFP2 is shown in yellow. Scale bars = 10 µm. Images were captured using a Zeiss AxioImager Z.2 with Apotome2 at x100 magnification. (E) Quantification of roGFP2 and GFP Raw Integrated Density. Data were plotted as the ratio of roGFP2 to GFP which was normalized to organism diameter. ****, *P<*0.0001; **, *P*<0.01 by ordinary one-way ANOVA. Numbers of organisms quantified are noted along the x-axis.

We transformed these constructs into Ctr, infected cells, and induced the SS_GFP, GFP_VAA_, and GFP_VDD_ with 20 nM aTc at 16 hpi. We performed live-cell imaging at 20 hpi, a timepoint where RBs are primarily present, and 28 hpi, a timepoint where both RBs and EBs are present. We observed the expected localization of SS_GFP to the periplasm and GFP_VAA_ and GFP_VDD_ to the cytoplasm (Fig. 1B). Next, we measured GFP and mCherry raw integrated density as well as diameter for each organism in a set number of inclusions randomly selected from each sample. We separated the quantified organisms into categories of RB and EB based on their size of ∼1 µm and ∼0.3 µm, respectively (31). Thus, any organism greater than or equal to 0.8 µm was categorized as an RB and any organism less than or equal to 0.799 µm was categorized as an EB. We assumed large intermediate body (IB) organisms would be classified in the RB grouping and small IB organisms would be classified in the EB grouping. For SS_GFP, GFP_VAA_, and GFP_VDD_, we observed significantly greater GFP fluorescence for RBs at 20 and 28 hpi than EBs at 28 hpi (Fig. 1C). In contrast, when quantifying mCherry fluorescence for SS_GFP, GFP_VAA_, and GFP_VDD_ expressing strains, we observed more consistent values between RBs and EBs (Fig. S1A), even if some differences were statistically significant. We wanted to verify that the changes we observed in GFP fluorescence between RBs and EBs was not simply due to a change in GFP protein level. To test this, we performed western blots on whole cell lysates and probed for GFP. There were no measurable differences in the induced GFP protein levels between 20 and 28 hpi for the SS_GFP, GFP_VAA_, or GFP_VDD_ strains (Fig. S1B and C). From these data, we conclude that the cytoplasmic GFP fluorescence patterns exactly match that of the periplasmic GFP fluorescence with all GFP signals decreasing in EBs in a manner independent of GFP expression.

Our results with GFP are consistent with the effect of increasing oxidation over the course of the developmental cycle negatively impacting GFP folding both in the cytosol and periplasm. To further test this idea, we used the redox-sensitive GFP2 (roGFP2) system that has been generated to study redox dynamics *in vivo* (46). Using this system, the ratio between roGFP2 and GFP fluorescence can be measured, with a decrease in the ratio indicating reduction and an increase in the ratio indicating oxidation. However, we were unable to fuse the SS to roGFP2 and detect or quantify periplasmic fluorescence in Ctr. Therefore, we transformed a plasmid encoding cytoplasmic roGFP2 into Ctr, infected cells, and performed live imaging at 20 and 28 hpi (Fig. 1D). We measured GFP raw integrated density, roGFP2 raw integrated density, and diameter for each organism in a set number of inclusions that were randomly selected. Based on organism size as described above, we separated the organisms into categories of RB and EB. The roGFP2/GFP ratio was decreased in RBs at 20 and 28 hpi, indicating reduction, and increased in EBs at 28 hpi, indicating oxidation (Fig. 1E). These data signify that the roGFP2 system is successful at categorizing EBs and RBs based on their redox state, supporting our previous GFP_VAA_ and GFP_VDD_ studies. Overall, these data support that the periplasm of the RB is reducing as compared to the oxidizing conditions of the EB.

### Periplasmic GFP fluorescence does not colocalize with hctB or dsbA transcripts

Observing that SS_GFP exhibited substantially decreased fluorescence in EBs at 28 hpi, we hypothesized that the SS_GFP would not colocalize with *hctB* transcripts, an EB-specific marker. We infected cells with the SS_GFP strain, induced at 16 hpi with 20 nM aTc, fixed coverslips at 28 hpi, and performed RNA-fluorescence in situ hybridization (FISH) to label *hctB* or *dsbA* mRNA. Of note, and consistent with late gene status, when we probed for *hctB* or *dsbA* at 20 hpi using RNA-FISH, we observed minimal to no labeling, inhibiting the possibility for quantification at this timepoint (Fig. S2). Importantly, at 28hpi, the constitutively expressed, redox-insensitive mCherry colocalized with *hctB* as indicated by a Pearson’s Coefficient near the perfect colocalization value of 1 whereas SS_GFP did not colocalize with *hctB* (Fig. 2A and B). Next, we suspected that if *dsbA* was transcribed as a late-cycle gene in the developmental cycle and promoted oxidation of substrates, then *dsbA* transcripts would not colocalize with SS_GFP fluorescence. We observed decreased colocalization for SS_GFP to *dsbA* than for mCherry to *dsbA* (Fig. 2C and D). These data suggest that the periplasm of *Chlamydia* only becomes oxidizing after DsbA is expressed.

**Figure 2:**
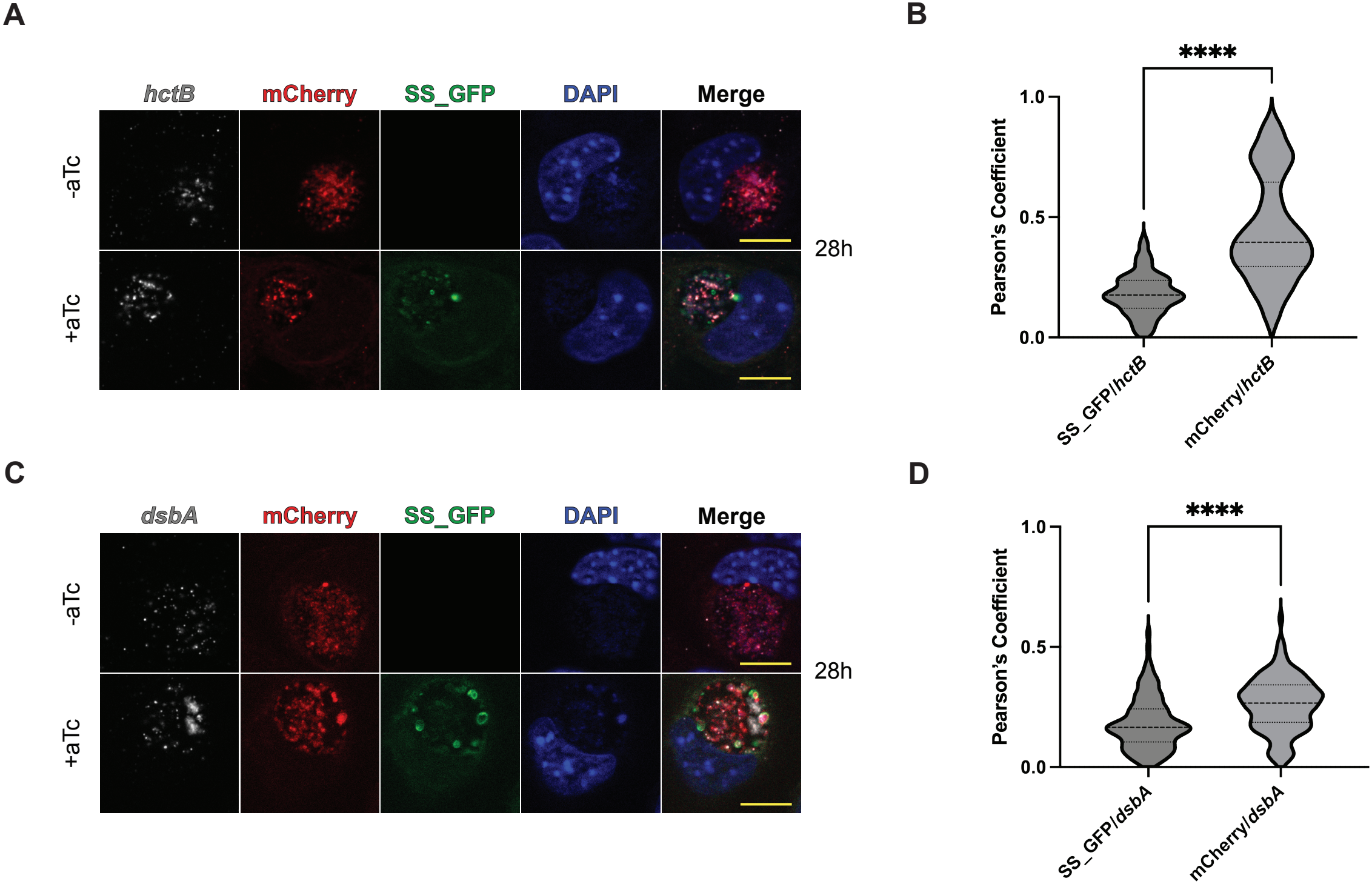
Periplasmic GFP fluorescence does not colocalize with *hctB* or *dsbA* transcripts. (A and C) Representative images of the SS_GFP strain induced at 16 hpi with 20 nM anhydrotetracycline (aTc) and fixed at 28 hpi. RNA-FISH was performed to label *hctB* and *dsbA* (gray). GFP is shown in green and mCherry is shown in red. DAPI was used to label DNA (blue). Scale bars = 10 µm. Images were captured using a Zeiss AxioImager Z.2 with Apotome2 at x100 magnification. (B and D) Measure of colocalization between SS_GFP or mCherry with *hctB* or *dsbA*. Pearson’s Coefficient displayed on the y-axis indicating random colocalization with a value of 0 and perfect colocalization with a value of 1. ****, *P<*0.0001 By a paired t test. 117 inclusions total were measured from 3 biological replicates.

### Analysis of chlamydial dsbAB genes

Given that all genes in Ctr are temporally regulated, we aimed to determine the transcriptional profile of *dsbA* and *dsbB* over the course of the developmental cycle. Prior studies have reported mixed results categorizing *dsbA* and *dsbB* as both mid- and late-cycle genes (11, 26). To classify *dsbA* and *dsbB* transcripts more definitively, we performed reverse transcription-quantitative PCR (RT-qPCR) using RNA collected from wild-type (WT) Ctr L2 over its developmental cycle. First, we validated transcripts for known early-, mid-, and late-cycle genes; *euo* (47), *clpP2* (48), and *omcB* (49), respectively (Fig. S3A). We also measured the highly abundant *16S rRNA* as its transcript levels are proportional to growth rate. Both *dsbA* and *dsbB* showed transcript profiles consistent with *omcB*, where transcripts increased substantially between 14 and 24 hpi (Fig. S3A). This transcript profile is consistent with the *dsbA* FISH results and further support that *dsbA* and *dsbB* are transcribed as late-cycle genes, which function in the process of secondary differentiation and EB production in Ctr.

We performed a multiple sequence alignment to compare the DsbA/B orthologs of other Gram-negative organisms and Ctr. We aligned the DsbA and DsbB protein sequences for Ctr serovars D and L2 to *Chlamydia pneumoniae*, *E. coli*, *Pseudomonas aeruginosa*, and *Yersinia pestis*. We observed various regions in the sequence alignment that had low percent identity as well as many gaps within the alignment (Fig. S3B). These results suggest that chlamydial DsbA and DsbB may be distinct from other orthologs and potentially possess a more nuanced function in the developmental cycle of *Chlamydia*. On the sequence alignment, we highlighted important domains in DsbA and DsbB. Of note, TOPCONS analysis supports the presence of a TM domain in DsbA, again highlighting that chlamydial DsbA is unique from other DsbA orthologs in this manner (Fig. S3C).

Prior data have shown DsbA and DsbB to be a redox pair in Ctr (41). We used AlphaFold3 to generate a predictive model of DsbA and DsbB interaction. The red residues indicated in the AlphaFold3 structure note the redox active motive (CLLC) of DsbB which is exposed to the DsbA thioredoxin-like fold (Fig. S3D) with the body of DsbA presumably exposed to the periplasm. The ipTM score of 0.7 indicates a gray zone where the positions of the subunits within the complex may be correct or incorrect (50), and the pTM score of above 0.5 indicates the predicted structure of each protein may be similar to its endogenous folding *in vivo* (50). Thus, this model displays how the subunits of DsbA and DsbB may interact within the inner membrane.

### Knockdown of dsbB by CRISPR interference decreases infectious progeny production

To understand how Ctr responds to decreased *dsbA* or *dsbB* transcript levels, we next created inducible CRISPR interference (CRISPRi) constructs targeting the *dsbA* intergenic region or *dsbB* using a targeting CRISPR RNA (crRNA) and catalytically inactive Cas12 (dCas12) (43, 51). We also utilized an empty vector (EV) construct with no targeting crRNA but expressing only the dCas12 alone as a control. To achieve tighter control over the expression of dCas12, a tet promoter (inducible by aTc) and riboswitch (inducible with theophylline) were cloned 5’ to the dCas12. These constructs were transformed into Ctr L2 and used to infect cells. To validate equal expression of the dCas12 in the *dsbA* and *dsbB* knockdown strains or the EV control, we induced with 5 nM aTc and 0.5 mM theophylline at 4 hpi and measured transcripts at 24 hpi. Induced *dCas12* transcript levels remained consistent between all three strains (Fig. 3A). Importantly, we saw a significant reduction in *dsbA* transcripts (∼71%) but no reduction in *dsbB* transcripts in the *dsbA* targeting strain (Fig. 3B). We also noted a significant decrease in *dsbB* transcripts (∼54%) in the *dsbB* knockdown strain (Fig. 3B). Next, we measured control developmental cycle genes (*euo*, *clpP2*, and *omcB*) as well as other *dsb* genes (*dsbD*, *dsbH*, and *dsbJ*) for the *dsbA* and *dsbB* knockdown strains or the EV control and observed minimal or no changes (Fig. 3).

**Figure 3:**
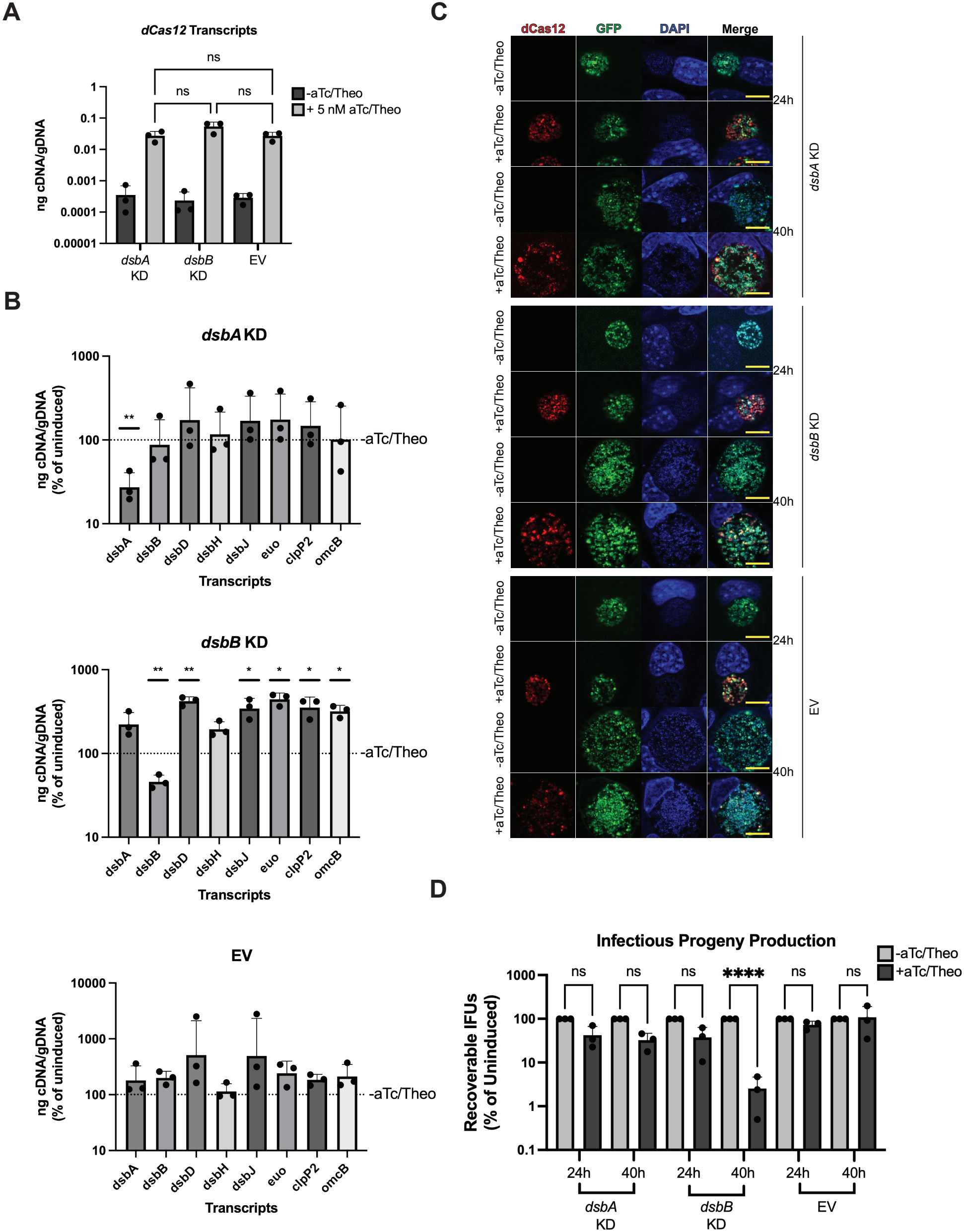
*dsbB* knockdown impacts infectious progeny production. (A) Assessment of *dCas12* transcripts in the *dsbAB* or *dsbB* knockdown (KD) strains or the empty vector (EV) strain. Ratio of cDNA normalized to gDNA and plotted on a log scale. Samples were induced at 4 hpi with 5 nM anhydrotetracycline (aTc) and 0.5 mM theophylline and harvested at 24 hpi. ns, not significant by ordinary one-way ANOVA. Data are representative of three biological replicates. (B) Measurement of temporal gene regulation and confirmation of *dsbAB* or *dsbB* knockdown in the *dsbAB* or *dsbB* knockdown (KD) strains, respectively, or the empty vector (EV) strain. *dsbA*, *dsbB*, *dsbD*, *dsbH*, *dsbJ*, *euo*, *clpP2*, and *omcB* transcripts are shown on the x-axis. Ratio of cDNA normalized to gDNA shown as the percent of the uninduced sample and plotted on a log scale. The uninduced sample is indicated by the dotted line. Samples were induced at 4 hpi with 5 nM aTc and 0.5 mM theophylline and harvested at 24 hpi. **, *P<*0.01; *, *P<*0.05; others not indicated are not significant by paired t test. Data represent three biological replicates. (C) Immunofluorescence (IF) of *dsbAB* or *dsbB* KD and EV at 24 and 40h. Samples were induced at 4 hpi with 5 nM aTc and 0.5 mM theophylline, aldehyde-fixed, and stained for dCas12 (red) and DAPI (blue). GFP constitutively expressed from the plasmid is shown in green. Scale bars = 10 µm. Images were captured using a Zeiss AxioImager Z.2 with Apotome2 at x100 magnification. (D) Inclusion Forming Unit Assay (IFU) following *dsbAB* or *dsbB* KD and EV at 24 and 40h. Samples were induced with 5 nM aTc and 0.5 mM theophylline at 4 hpi. IFUs were normalized to the uninduced samples and plotted on a log scale. ****, *P<*0.0001; ns, not significant by ordinary one-way ANOVA. Data represent three biological replicates.

Following our knockdown confirmation studies, we used IF imaging to visualize Ctr morphology following *dsbA* or *dsbB* knockdown at 24 and 40 hpi. We saw no morphological differences in the *dsbA* or *dsbB* knockdown strains or our EV control (Fig. 3C). We next quantified recoverable inclusion forming units (IFUs) as a readout of the number of infectious EBs produced. After infecting cells with Ctr knockdown strains and inducing as described above, samples were harvested at 24 hpi and titrated onto a fresh monolayer of cells. Inclusions in this secondary infection were counted, and each is derived from an infectious EB in the primary infection. These IFU data only revealed a significant reduction at 40 hpi following *dsbB* knockdown but not *dsbA* knockdown (Fig. 3D). These data suggest that a reduction in *dsbB* transcripts causes a decline in infectious progeny without a noticeable impact on Ctr bacterial or inclusion morphology.

### Overexpression of DsbAB halts Ctr development

To observe whether altering DsbA, DsbB, or DsbAB levels impacted the Ctr developmental cycle, we created overexpression constructs where we fused a 6xHis tag to the C-terminus of DsbA (DsbA_6xH), DsbB (DsbB_6xH), or DsbB co-expressed with DsbA (DsbAB_6xH). We transformed these plasmids into Ctr L2, infected cells, and induced overexpression or not at 16 hpi with 20 nM anhydrotetracycline (aTc). We performed immunofluorescence (IF) imaging with samples that were fixed at 24 and 40 hpi. No notable changes were observed when overexpressing DsbA_6xH or DsbB_6xH. However, severe morphological impacts were observed when overexpressing both DsbA and DsbB at 24 and 40 hpi (Fig. 4A-C). Supporting this, inclusion area showed a significant reduction at 40 hpi following DsbAB_6xH overexpression (Fig. S4). Higher magnification images were used to observe the 6xHis tag staining around the periphery of the bacteria, supporting periplasmic localization of DsbA and DsbB in each of the strains tested (Fig. 4D).

**Figure 4:**
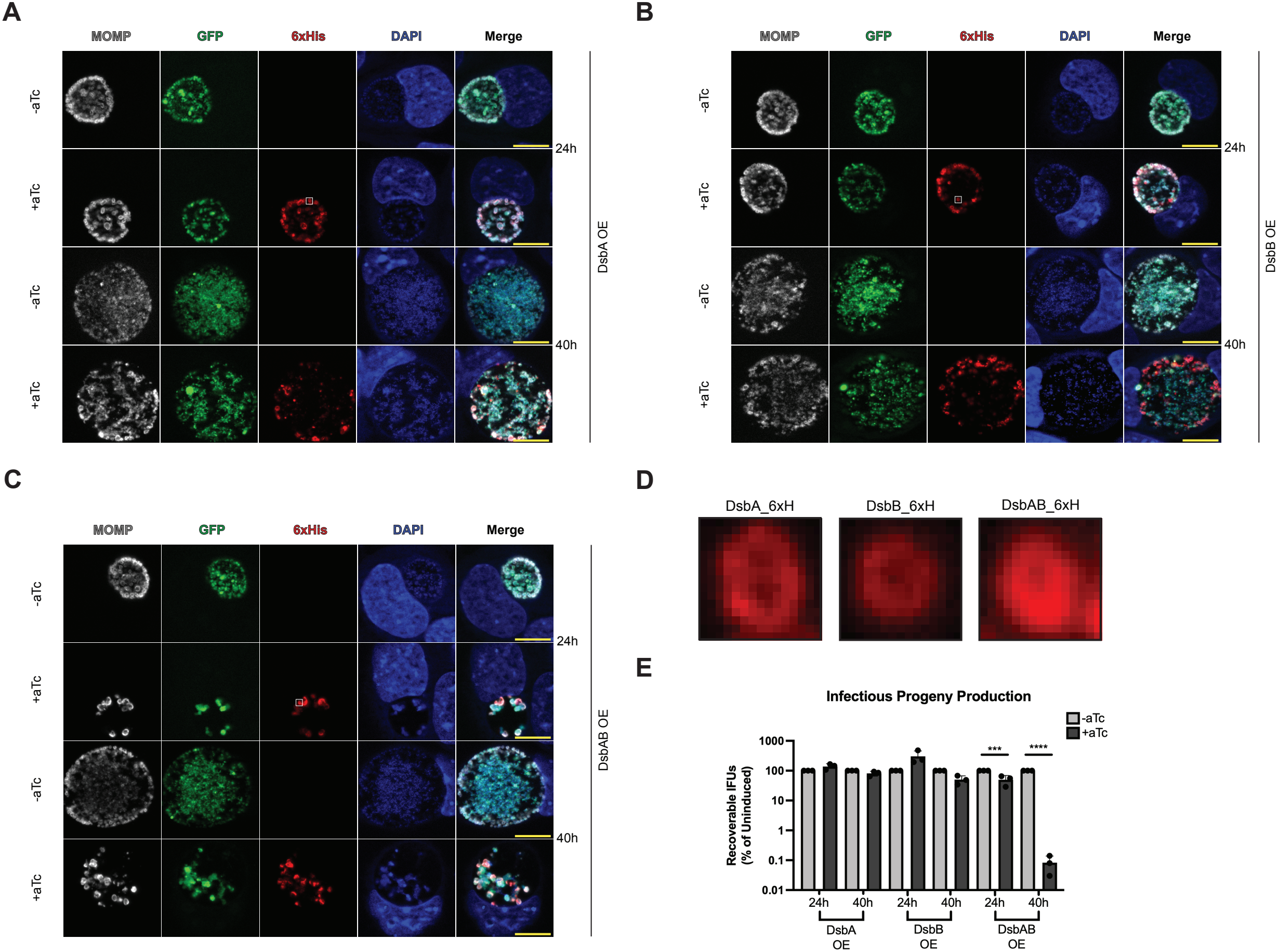
Overexpression of the *dsbAB* operon negatively impacts Ctr development. (A, B, and C) Immunofluorescence (IF) of DsbA_6xH, DsbB_6xH, or DsbAB_6xH overexpression at 24 and 40h. Samples were induced at 16 hpi with 20 nM anhydrotetracycline (aTc), aldehyde-fixed, and stained for major outer membrane protein (MOMP in gray), 6xHis (red), and DAPI (4’,6-diamidino-2-phenylindole in blue). GFP constitutively expressed from the plasmid is shown in green. Scale bars = 10 µm. Images were captured using a Zeiss AxioImager Z.2 with Apotome2 at x100 magnification. (D) representative localization of induced DsbA_6xH, DsbB_6xH, or DsbAB_6xH in an individual organism. White boxes in panels A, B, and C represents chosen bacteria for the zoomed image. (E) Inclusion Forming Unit Assay (IFU) following DsbA_6xH, DsbB_6xH, or DsbAB_6xH overexpression at 24 and 40h. Samples were induced with 20 nM aTc at 16 hpi. IFUs were normalized to the uninduced samples and plotted on a log scale. ****, *P<*0.0001; ***, *P*<0.001; not indicated are not significant by ordinary one-way ANOVA. Data represent three biological replicates.

We next quantified how overexpression of DsbA_6xH, DsbB_6xH, and DsbAB_6xH impacted chlamydial development by measuring IFUs. We infected cells with these Ctr overexpression strains, induced with 20 nM aTc at 16 hpi, and collected IFU samples at 24 and 40 hpi. Consistent with our IF data, overexpression of DsbA_6xH or DsbB_6xH alone did not reduce IFUs (Fig. 4E), whereas we observed a substantial reduction in IFUs with overexpression of DsbAB_6xH at 40 hpi (Fig. 4E). From these data we conclude that only the overexpression of DsbAB_6xH together causes a negative impact on Ctr, suggesting that DsbA and DsbB must function together, consistent with a redox pair.

### Overexpression of DsbAB halts Ctr division, replication, and secondary differentiation

We reasoned that the decrease in IFUs following DsbAB_6xH overexpression could be due to a block in division, DNA replication, or secondary differentiation or be the consequence of the generation of nonfunctional EBs. Ctr does not have peptidoglycan (PG) in its cell wall, rather PG is only transiently observed at the division septum (52, 53). To characterize the impact on Ctr division following overexpression of DsbAB_6xH, we infected cells, induced expression or not at 16 hpi with 20 nM aTc, pulse-labelled with EDA-DA (incorporated into PG), fixed coverslips with methanol at 24 hpi, and performed Click-iT chemistry to label PG in IF samples. As expected, in the uninduced sample we observed clear PG rings (Fig. 5A). However, when DsbAB overexpression was induced, as indicated by DsbB_6xH expression, PG labeling was significantly reduced (Fig. 5A and B). This study was followed up by measuring genomic DNA (gDNA) at 16, 24, and 40 hpi as a readout for bacterial replication. We observed no increase in gDNA levels from 24 to 40 hpi following induction of DsbAB_6xH overexpression (Fig. 5C), consistent with a block in Ctr replication. We then probed for HctB, a protein found exclusively in EBs (54–56), via western blot as a measure of secondary differentiation. Consistent with our IFU data and a block in replication, we quantified a significant decrease in the HctB to MOMP ratio following DsbAB_6xH overexpression, indicating reduced secondary differentiation (Fig. 5D and E). Overall, these data indicate that overexpressing DsbAB_6xH has a significant negative impact on chlamydial growth and development.

**Figure 5:**
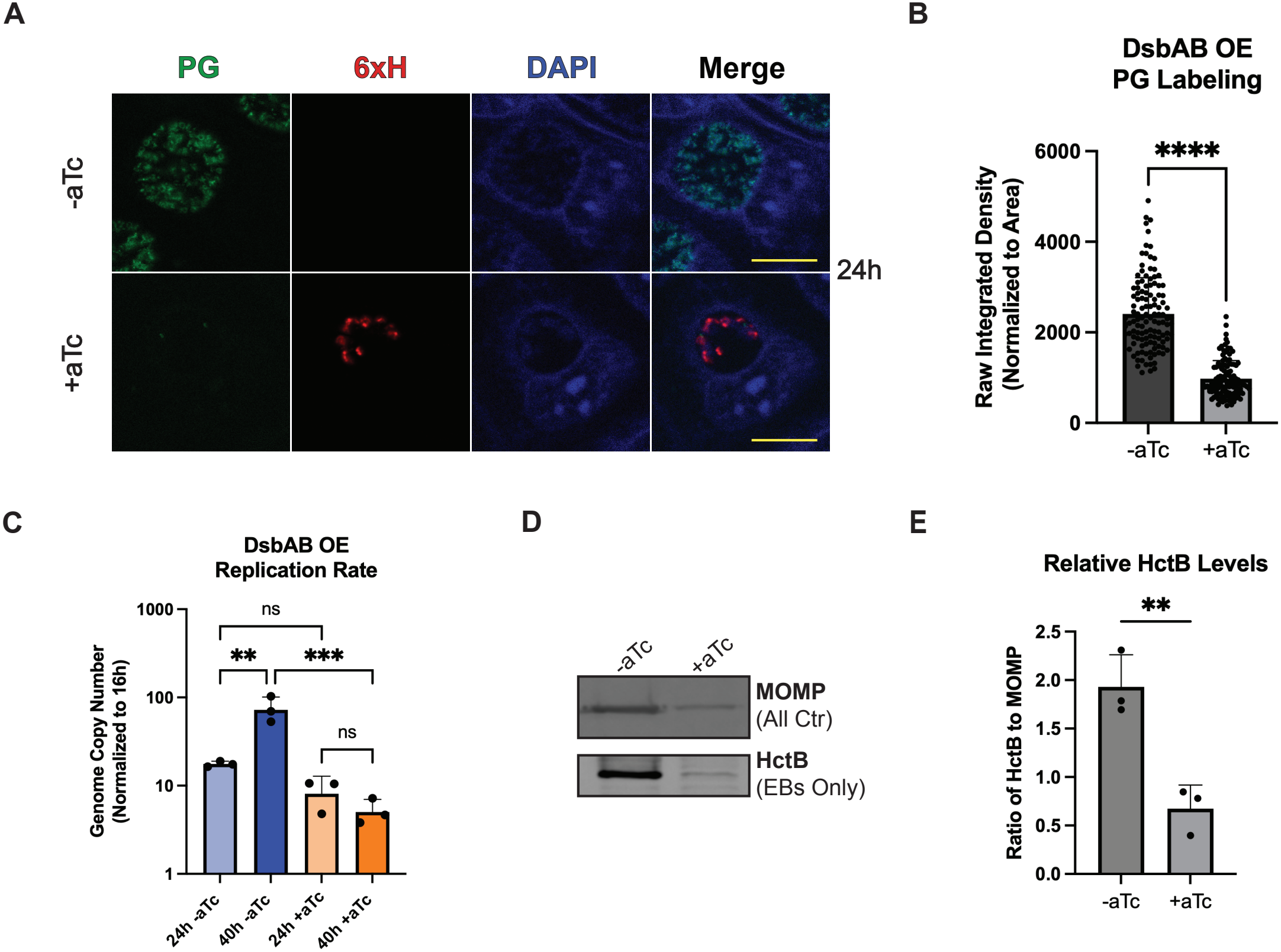
Replication is impaired following DsbAB_6xH overexpression. (A) Peptidoglycan (PG) labeling in green following DsbAB_6xH overexpression at 24h. Samples were induced at 16 hpi with 20 nM anhydrotetracycline (aTc) and methanol fixed. Samples were stained for 6xHis (red). DAPI was used to label DNA in blue. Scale bars = 10 µm. Images were captured using a Zeiss AxioImager Z.2 with Apotome2 at x100 magnification. (B) Quantification of PG labeling in the DsbAB_6xH overexpression strain. Raw Integrated Density for the PG channel was normalized to the measured inclusion area and plotted on the y-axis. ****, *P<*0.0001 by a paired t test. 120 inclusions were quantified for 3 biological replicates. (C) Measurement of genomic DNA (gDNA) quantified by qPCR following overexpression of DsbAB_6xH induced at 16 hpi with 20 nM anhydrotetracycline (aTc). gDNA samples were harvested at 16, 24, and 40 hpi. Samples were normalized first to genome copy number then to the 16 hpi sample and plotted on a log scale. ***, *P<*0.001; **, *P*<0.01; ns, not significant by ordinary one-way ANOVA. Individual points are representative of three biological replicates. (D) Western blot of HctB (EBs only) and MOMP (all Ctr) levels after inducing DsbAB_6xH overexpression at 16 hpi with 20 nM aTc and harvesting protein at 40 hpi. Blot is representative of three biological replicates. (E) Quantification of HctB levels from panel D. The y-axis is displayed as the ratio of HctB to MOMP. **, *P*<0.01 by an unpaired Welch’s t test. Data are representative of three biological replicates.

### Periplasmic GFP fluorescence is reduced following overexpression of DsbAB

We next wanted to test whether DsbAB_6xH overexpression alters periplasmic GFP fluorescence. Before doing so, we first determined whether extended overexpression of SS_GFP was detrimental to Ctr since this was critical to the subsequent experimental design. We infected cells with the SS_GFP strain described above, induced or not SS_GFP at the time of infection (TOI) with 20 nM aTc, and fixed coverslips for IFA or harvested IFUs. There were no observable impacts to Ctr morphology and IFUs at 24 or 40 hpi following constitutive expression of SS_GFP (Fig. S5). Therefore, we conclude that, like constitutive expression of cytosolic fluorescent proteins, there are no significant growth impacts of expressing a periplasmic localized fluorescent protein.

Having established that constitutive SS_GFP was well tolerated by Ctr, we next modified our transformation plasmid to introduce *SS_GFP* into the plasmid backbone such that SS_GFP is expressed using the neisserial promoter previously described (57). We then introduced an aTc- and theophylline-inducible *dsbAB_6xH* cassette into this plasmid. We transformed this plasmid into *C. trachomatis* L2 to test whether inducible expression of DsbAB_6xH altered SS_GFP fluorescence. We infected cells with this strain and induced, or not, expression of DsbAB_6xH at 20 hpi with either 2 or 10 nM aTc and 0.5 mM theophylline. A four-hour induction time was chosen for analysis to allow for expression of DsbAB_6xH while limiting the negative impacts of their expression as previously noted (Fig. 5). We confirmed DsbB_6xH expression in aldehyde fixed cells but noted that fixation abrogated SS_GFP fluorescence (data not shown). We then measured live-cell GFP fluorescence in uninduced and induced cultures at 24 hpi. As shown in Figure 6 (A&B), inducing DsbAB_6xH expression caused a marked and significant reduction in total GFP fluorescence within the inclusion at 24 hpi at the higher concentration of aTc whereas the lower aTc concentration was not significantly different from the uninduced control but did trend lower (P=0.065). In observing the samples, it appeared that there was a qualitative difference in the localization of the GFP with signal appearing in the cytosol of some bacteria expressing DsbAB_6xH. To quantify this, we subsequently assessed the percentage of organisms within each inclusion displaying periplasmic versus cytoplasmic fluorescence within inclusions. We only counted “periplasmic” fluorescence if there was a clear signal at the periphery of the organism (either a full or partial ring). This analysis showed that overexpression of DsbAB_6xH resulted in a loss of periplasmic GFP fluorescence with a concomitant increase in the localization of GFP in the cytosol as compared to the uninduced control (Fig. 6C). Overall, these data demonstrate a concentration dependent, negative correlation between DsbAB_6xH expression and SS_GFP fluorescence within the periplasm.

**Figure 6:**
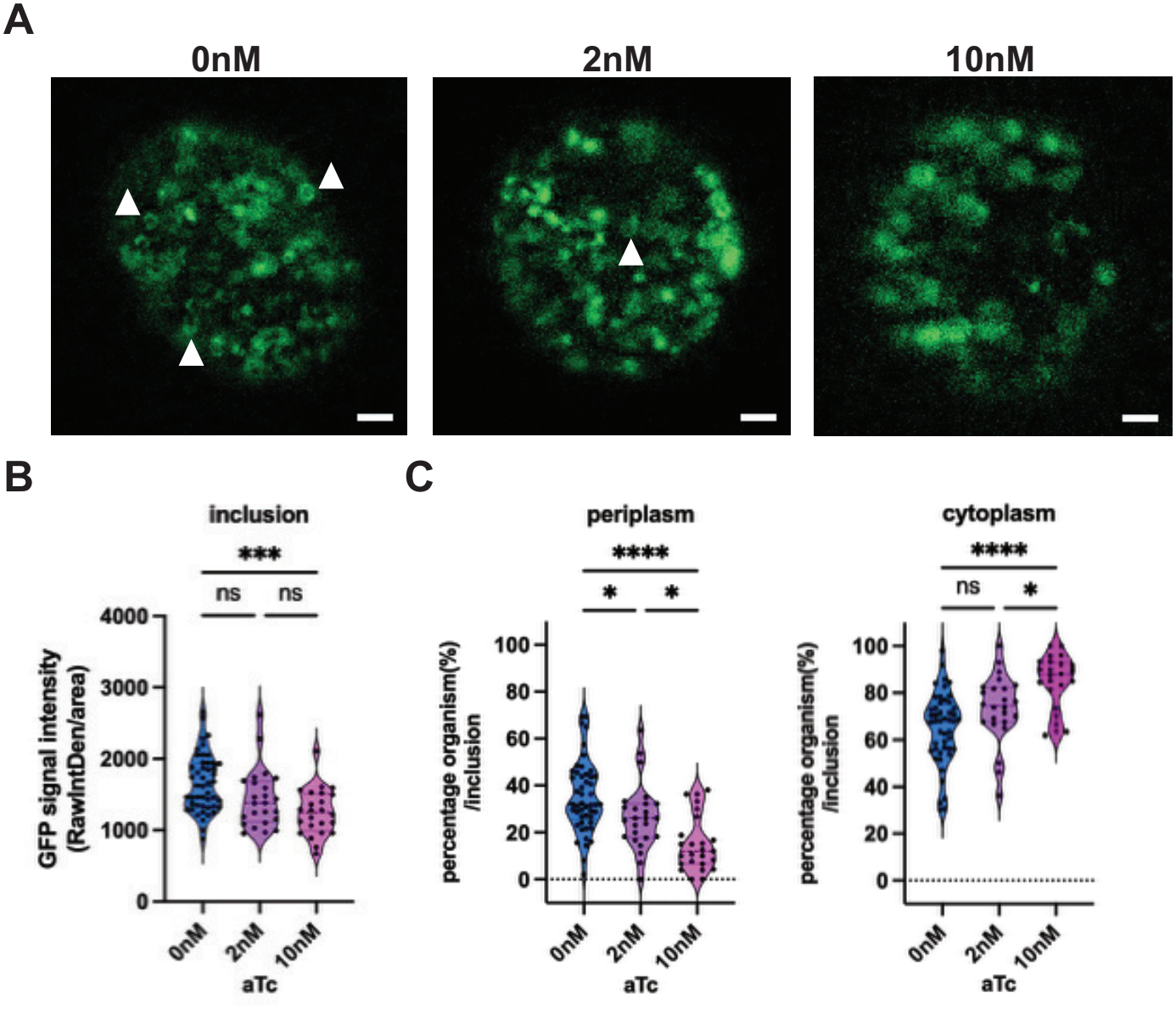
DsbAB_6xH overexpression reduces SS_GFP fluorescence. (A) Representative live images at 24 hpi of the SS_GFP following DsbAB_6xH overexpression induced at 20 hpi with 2 or 10 nM anhydrotetracycline (aTc) and 0.5 mM theophylline. SS_GFP is shown in green. Scale bars = 2 µm. Images were captured using a Zeiss AxioImager Z.2 with Apotome2 at x100 magnification. White arrowheads indicate examples of peripheral GFP signal. (B) Quantification of inclusion-wide SS_GFP Raw Integrated Density normalized to inclusion area. ***, *P<*0.001; ns, not significant by ordinary one-way ANOVA with Tukey’s multiple comparisons test. Samples were measured across three biological replicates. (C) Categorization of the percentage of organisms per inclusion in (B) where GFP is localized to the periplasm or cytoplasm. ****, *P<*0.0001; *, *P<*0.05; ns, not significant by ordinary one-way ANOVA with Tukey’s multiple comparisons test.

### Chlamydial Tsp is unique in possessing multiple cysteines

We next wanted to explore the practical implications on chlamydial physiology of a periplasmic redox shift during secondary differentiation. *Chlamydia* spp. possess a number of periplasmic and cytoplasmic proteins that are uniquely enriched in cysteines compared to non-chlamydial orthologs (unpublished observation). We predict that cysteine enrichment allows for novel redox-based regulation of these proteins. We and others have shown that the Gram-negative conserved, periplasmic located <u>T</u>ail <u>s</u>pecific <u>p</u>rotease, Tsp, is critical for formation of infectious EBs (36, 37). An amino acid sequence comparison of Tsp reveals that pathogenic *Chlamydia* spp. contain varying numbers of cysteine residues (ranging from 3 to 9, not including cysteines in the Sec secretion signal [absent in mature protein]) that are not conserved in Tsp orthologs from environmental chlamydia and non-chlamydial species (Fig. S6A). Tsp from *C. trachomatis* has two cysteines conserved throughout *Chlamydia* spp. (C186 and C252) and a third cysteine (C106) conserved across *C. trachomatis* serovars along with *Chlamydia muridarum* and *Chlamydia suis*. The cysteines are present in the N-terminal domain (C106 and C186), which serves an unknown function, and the PDZ domain (C252), thought to facilitate Tsp-substrate interactions (Fig. S6A-D). We hypothesize that the Tsp cysteines allow for regulation of Tsp activity via oxidation, with Tsp activity abrogated as periplasmic oxidation increases during RB to EB differentiation. Indeed, an AlphaFold model of Tsp with cysteines substituted with alanines does not show alterations in protein structure, suggesting that the cysteines might not be required for proteolytic activity (Fig. S6E).

### The cysteines in Tsp impact protein stability, are not required for activity, and confer sensitivity to oxidation

To test our hypothesis that the Tsp cysteines are not required for activity, we constructed single, double, and triple cysteine to alanine recombinant 6xHis-tagged Tsp mutants which were then purified from *E. coli* for activity testing. We also purified S455A catalytic Tsp mutants with or without cysteines to serve as negative controls. We previously noted that catalytically active Tsp purifies as fragments that contain less full-length protein than the S455A catalytic mutant (36). These findings were also observed when comparing the WT Tsp and cysteine mutants versus the S455A mutants (Fig. 7A). Probing purified Tsp WT and mutants with antibodies targeting the N-terminal 6xHis-tag (Fig. 7B), an N-terminal Tsp peptide (Fig. 7C), or a C-terminal Tsp peptide (Fig. 7D; peptide locations shown in Fig. S1A) revealed differences in the amount of full-length protein and fragmentation patterns across the Tsp types. Loss of all cysteines or the pan-chlamydial C252A, specifically, appeared to increase levels of full-length protein and suggest that cysteine content impacts protein stability.

**Figure 7:**
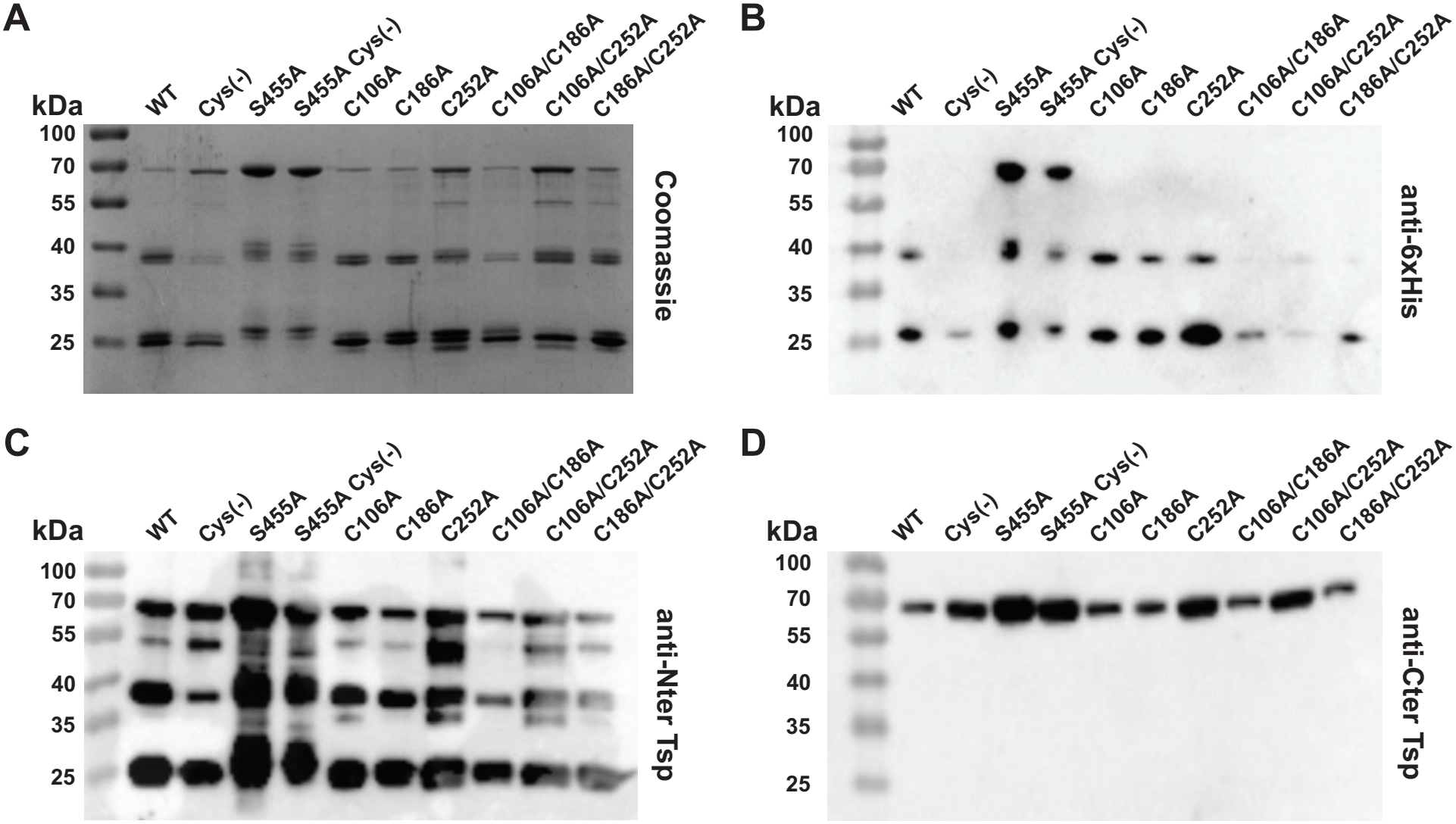
The stability of purified recombinant Tsp is impacted by cysteine residues. One µg of Tsp WT, cysteine to alanine mutants (single, double, and triple), and catalytic S455A mutants with or without cysteines (converted to alanine) were resolved on 10% SDS-PAGE gels and visualized with Coomassie brilliant blue staining (A) or transferred to nitrocellulose for western blotting. Antibodies targeting the N-terminal 6xHis-tag (B), an N-terminal epitope (C), or a C-terminal epitope (D) were used for western blotting (epitope locations shown in Fig. S6A). Fragmentation patterns and relative abundance of full length Tsp varies with cysteine content. Protein size markers are listed to the left of each image in kDa, the expected size of full length Tsp is 70 kDa. Images are representative of two separate protein purifications.

We next assessed whether the cysteines were required for activity versus the model substrate β-casein. Tsp with or without cysteines was able to degrade β-casein and generated similar β-casein fragmentation patterns (Fig. 8). Similar activity results were obtained with the single and double cysteine to alanine Tsp mutants (Fig. S7). A quantitative degradation assay with FITC-labelled β-casein confirmed that the cysteine-free Tsp and WT Tsp had equivalent activity (Fig. 8B). Consistent with our hypothesis that cysteines render Tsp activity sensitive to oxidation, treatment of WT Tsp, but not cysteine-free Tsp, with H_2_O_2_ resulted in reduced activity towards β-casein (Fig. 8C and D). Treatment with H_2_O_2_ also resulted in a reduced amount of full-length WT Tsp compared to the cysteine-free Tsp (Fig. 8D). The activity of Prc from *E. coli*, which naturally lacks cysteines, was not sensitive to treatment with H_2_O_2_. Collectively, the results support that cysteines are not required for Tsp activity and that the presence of cysteines impacts Tsp stability and results in reduced activity under oxidizing conditions.

**Figure 8:**
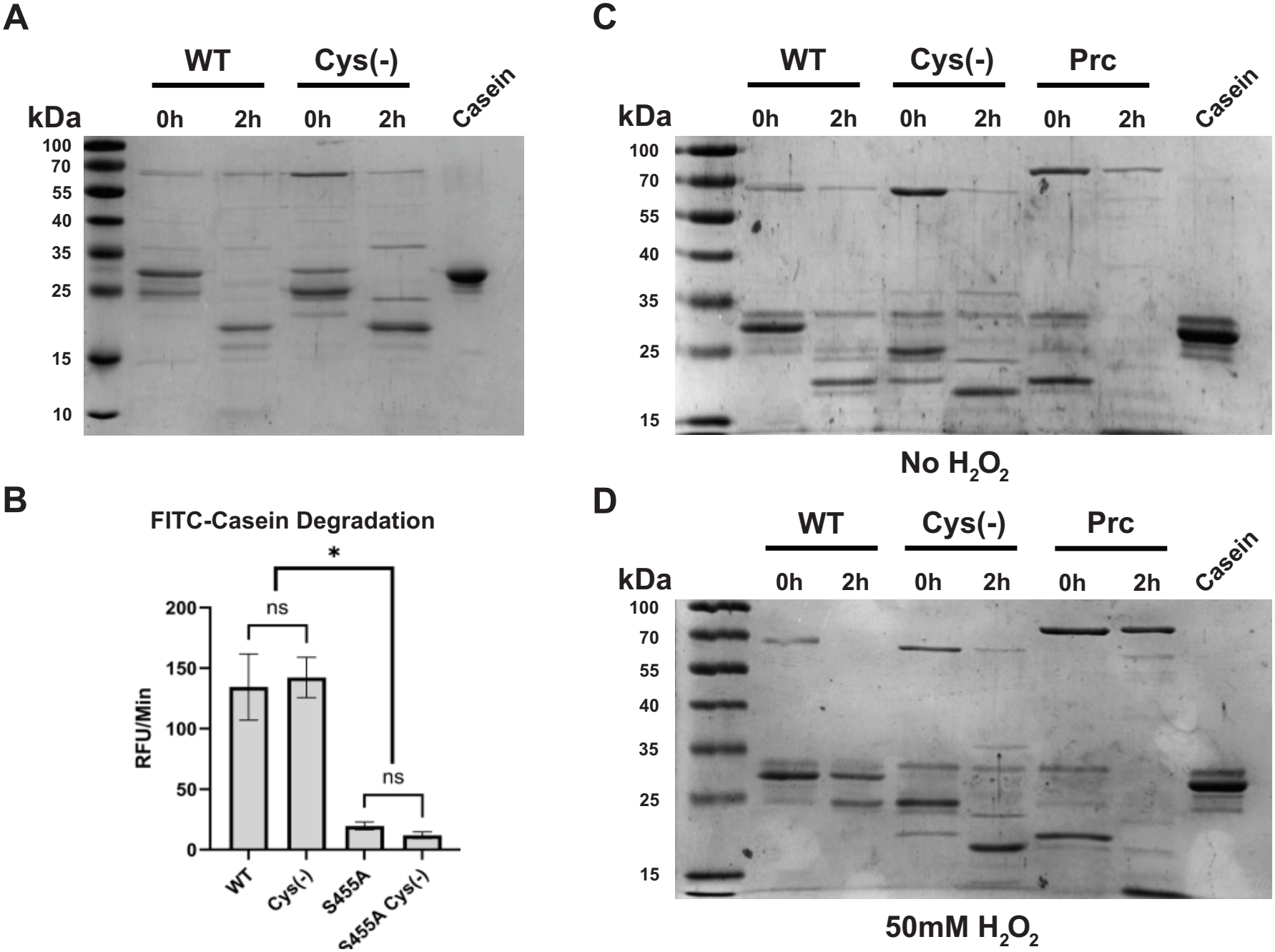
Cysteine-free Tsp retains proteolytic activity but loses sensitivity to oxidation. (A) Qualitative casein protease assays with the model substrate β-casein confirm activity for WT and cysteine-free Tsp along with similar degradation patterns. Casein was incubated with WT or cysteine-free Tsp for two hours. Proteins were then separated on 12% SDS-PAGE gels and visualized with Coomassie brilliant blue. (B) FITC-casein was incubated with WT Tsp or cysteine-free Tsp, as well as cysteine-competent and cysteine-deficient S455A catalytically inactive mutants. Cysteine-free Tsp has equivalent activity to WT Tsp. Error bars represent SEM from four trials with at least two separate protein purifications, * denotes statistical significance (p < 0.05) by a one-way ANOVA and Tukey’s post-hoc test. (C) and (D) WT Tsp and cysteine-free Tsp, along with *E. coli* Prc as a control (naturally lacks cysteines), were incubated with or without 50 mM H_2_O_2_ prior to the addition of casein. The ability to degrade casein was abrogated in the cysteine-competent Tsp under oxidizing conditions, while activity of cysteine-free Tsp and Prc remained unaffected. Reaction samples were resolved on 12% SDS-PAGE gels and visualized with Coomassie brilliant blue staining. Images in A, C, and D are representative of three experimental replicates with two separate protein purifications. Protein size markers are shown to the left of gels in A, C, and D in kDa. Expected sizes of the full length proteins are 70 kDa Tsp, 76 kDa Prc, and 25 kDa casein.

## Discussion

The process of secondary differentiation in *Chlamydia* is an essential aspect of its developmental cycle that must be tightly coordinated to allow an individual RB to respond to its environmental conditions and transition to the infectious EB form. Recent work has described signals and factors linked to this critical step including c-di-AMP and redox levels (23, 58). These mechanisms must occur in a tightly regulated, homeostatic manner to allow Ctr to successfully differentiate from the RB to the EB. Unique protein repertoires complement the distinct functions of the RB and EB (59–61). The larger RB is responsible for undergoing multiple rounds of replication and must eliminate or otherwise inhibit division and other replication-associated proteins to achieve the condensed, infectious, and non-replicative EB during secondary differentiation (6). As Ctr is a Gram-negative organism, protein turnover via chlamydial proteases in the inner and outer membranes, cytoplasm, and periplasm are one means to achieve this to assist in RB to EB differentiation (19, 36, 45, 48, 62, 63). The COMC proteins of the RB must also become crosslinked to establish the rigid outer membrane of the infectious EB (6, 26, 31–35). Therefore, another key factor in secondary differentiation is arguably the oxidation of the periplasm and outer membrane to allow for this crosslinking.

That the periplasm of the RB might be reducing runs counter to what is dogmatic in Gram-negative bacteria. The periplasm of canonical Gram-negative bacteria is characterized by its oxidizing nature due to the action of DsbA on exposed Cys residues. After performing this function, reduced DsbA is oxidized by its partner protein, DsbB, to regenerate the pool of oxidized DsbA that can target other proteins. Prior *in vitro* work has characterized the chlamydial orthologs of DsbA and DsbB and demonstrated that their functions are conserved, albeit more weakly for DsbA in particular (41, 42). The same authors observed the accumulation of DsbA at later times during the developmental cycle consistent with the oxidation of the COMC, thus implying a link between them. Overall, these data suggest that, in contrast to model Gram-negative bacteria, the periplasm of the chlamydial RB is reducing, not oxidizing. However, this supposition has never been experimentally tested in *Chlamydia*.

Our recent findings demonstrated that increasing oxidation of the cytoplasm of *Chlamydia* can trigger its developmental cycle progression (23), thus positioning redox as a critical factor in chlamydial differentiation. We hypothesized that the periplasm of the RB must similarly undergo a redox shift during the developmental cycle that is essential for EB production. Therefore, we wanted to directly assess the redox state of the periplasm. To do this, we took advantage of the inability of GFP to fold correctly in an oxidizing environment. Consequently, under increasing oxidation, GFP fluorescence decreases. We made constructs to assess GFP fluorescence in both the cytosol and periplasm, with the latter using the signal sequence from the periplasmic protease Tsp to direct GFP to this compartment (36). Consistent with prior reports of increasing oxidation over the course of the developmental cycle (23, 64), we observed decreasing GFP fluorescence in both the cytosol and periplasm as EBs accumulated. This was not a generalized decrease because GFP protein levels remained stable across timepoints and strains tested. Furthermore, the redox-insensitive mCherry fluorescence, while it trended lower, remained elevated in comparison. Similarly, roGFP2, a ratiometric redox-sensitive GFP reporter, displayed an increase in its ratio consistent with increasing oxidation. Together, these data exclude that decreasing GFP fluorescence in the periplasm is artifactual. Rather, these data support that the RB periplasm is reducing and that a redox shift occurs in this compartment during secondary differentiation.

To further explore how this redox shift occurs, we characterized the periplasmic DsbA/B dithiol oxidoreductase pair *in vivo* in Ctr. We demonstrated that the apparent *dsbAB* operon is transcribed late in the developmental cycle, coinciding with the timing of secondary differentiation (Fig. S3A). The Grieshaber lab recently characterized the *dsbAB* genes as being specific to the onset of secondary differentiation (i.e., “early” late genes in IB forms) as opposed to *hctB*, which is associated with DNA condensation in the EB (i.e., “late” late genes) (54–56, 65, 66). Unexpectedly, targeting the intergenic region of *dsbA* for CRISPR interference only impacted *dsbA* transcripts while having no apparent effect on *dsbB* transcripts – even though both show a similar pattern of transcription during the developmental cycle. This suggests that a cryptic internal promoter may be present within *dsbA* to drive *dsbB* transcription independently of *dsbA*. Further work is required to explore this possibility. Interestingly, decreased *dsbA* transcripts had no biological impact on *Chlamydia* whereas the opposite was true for decreased *dsbB* transcripts. Two possibilities for the former may be that the local environment of the RB/IB is sufficiently oxidized to allow for COMC crosslinking or that, during host cell lysis (32), the EBs become crosslinked, but further work is required to test these possibilities.

*Chlamydia* encodes other Dsb orthologs, including DsbD, DsbH, and DsbJ. Transcriptional studies indicate *dsbD*, *dsbH*, and *dsbJ* are late-cycle genes in the Ctr developmental cycle ((11) and data not shown). DsbH has been described as a periplasmic disulfide reductase that prevents non-native disulfide bonds from forming (67). DsbD may act to restore a substrate to its reduced state and is proposed to be a redox partner of DsbH, although this has not yet been confirmed to our knowledge (26). DsbJ has no known homologs in any other organisms and is a Dsb enzyme unique to *Chlamydia.* It is currently hypothesized that DsbJ regulates DsbH function, which may contribute to how the periplasm shifts from a reducing to oxidizing environment (26). How these enzymes interact with each other and function in Ctr secondary differentiation requires further investigation.

We also explored impacts of overexpression of DsbA or DsbB on chlamydial growth and observed that overexpression of either alone caused no phenotypic or developmental impacts (Fig. 4). However, overexpression of DsbA/B together caused detrimental effects to Ctr development including blocked cell division, smaller inclusions, halted replication, and arrested secondary differentiation (Fig 4, 5, and S4). These data support that DsbA and DsbB are redox partners in Ctr and that altering the developmental timing of their expression is detrimental to *Chlamydia*. How does DsbA/B activity inhibit further growth and replication in *Chlamydia*? This effect is presumably linked to increased oxidation of the periplasm earlier than is normal. Anecdotally, we have observed that many chlamydial orthologs of periplasmic proteins or protein domains exposed to the periplasm are enriched in cysteine residues (unpublished observation). This includes the Tsp ortholog we previously characterized as well as several cell division proteins (36). We hypothesize that the increasing oxidation of the periplasmic space by the action of DsbA/B alters the function of these proteins. To directly test whether DsbA/B expression increases oxidation in the periplasm, we evaluated the fluorescence of a GFP secreted into this compartment. Our data showed that periplasmic GFP fluorescence decreased after inducing expression of DsbAB_6xH, thus supporting this (Fig. 6). Furthermore, we observed a shift in the localization of GFP fluorescence from the periplasm to the cytoplasm (Fig. 6). This suggests the intriguing possibility that the oxidation of the periplasm inhibits secretion of proteins into this compartment. This requires further evaluation as it has interesting ramifications for chlamydial development and is clearly distinct from typical Gram-negative bacteria.

To directly test whether oxidation impacts the function of periplasmic proteins from *Chlamydia*, we purified recombinant wild-type or cysteine-to-alanine mutant isoforms of Tsp from *E. coli* and assessed their activity under reducing and oxidizing conditions in comparison to the *E. coli* ortholog, Prc. Our results highlight that exposing Tsp, but not Prc or Cys-free Tsp, to oxidizing conditions negatively impacts its activity and stability (Fig. 8). It is noteworthy that the Cys-free Tsp isoform retained activity in the presence or absence of oxidizing conditions. We previously noted that *Chlamydia* is very sensitive to changes in Tsp expression levels as both overexpression of Tsp and knocking down *tsp* have negative impacts on chlamydial growth and development (36). We were unable to complement a *tsp* knockdown with an additional copy of wild-type or mutant Tsp as this ultimately resulted in overexpression of Tsp that was detrimental to *Chlamydia* ((36) and unpublished observation). This further supports the idea that the function of the Cys residues in Tsp, and likely other periplasmic proteins, is to act as a redox sensor to alter protein function. Therefore, it is reasonable to speculate that, in this context, the expression of DsbA/B will limit Tsp activity to prevent overt toxicity linked to its expression.

In conclusion, our studies are the first to experimentally explore the redox state of the chlamydial periplasm over its developmental cycle. Unlike model Gram-negative bacteria, the *Chlamydia* periplasm is reducing during its growth and division and becomes oxidizing as a necessary step to ensure production of infectious organisms. This may inactivate, degrade, or relocalize proteins or induce some combination of all of these changes. Future work will mechanistically explore this hypothesis to better understand how oxidation of periplasmic proteins is a necessary step in chlamydial secondary differentiation. The DsbA/B proteins are essential for this function and may represent a potential therapeutic target to prevent dissemination of infections.

## Materials and Methods

### Primers, plasmids, and strains

A list of all primers, plasmids, and strains used in these studies can be found in Supplemental Table 1. Primers and gBlocks were ordered from Integrated DNA Technologies (IDT: Coralville, IA).

*E. coli* Bacterial Culture Conditions.

*E. coli* cloning strain XL1-Blue and protein expression strains C43(DE3) or BL21(DE3) ΔPAX were routinely cultured in Luria-Bertani (LB) broth with shaking or on LB agar plates, all at 37°C. Antibiotics were used for transformants as required for vector maintenance or confirmation of chromosomal markers: ampicillin (100 µg/mL), kanamycin (50 µg/mL), chloramphenicol (20 µg/mL), or combinations based on vector requirements.

### Strains and cell culture

McCoy mouse fibroblast cells were used for transformation, all IFU and IFA studies, qPCR, and protein extractions. For profiling transcripts of genes during the developmental cycle, human epithelial, HEp2, cells were used for harvesting RNA from the WT Ctr L2 strain. Dulbecco’s Modified Eagle’s Medium (DMEM; ThermoFisher) supplemented with 10% fetal bovine serum (FBS; Sigma, St. Louis, MO) and 10 µg/mL gentamycin was used to expand cell lines. Cells were tested for *Mycoplasma* using the LookOut Mycoplasma PCR detection kit (Sigma). For transformation, Ctr serovar L2/434/Bu EBs that lacked the endogenous plasmid (-pL2) were used. WT Ctr L2/434/Bu EBs were used for transcriptional profiling studies.

### Bioinformatics

Protein sequences from all organisms were obtained from the KEGG Genome Browser or Uniprot (68–71). Multiple sequence alignments for DsbA and DsbB were performed by utilizing Clustal Omega (72) with default settings and displayed in Jalview Version 2 (73). The Tsp multiple sequence alignment was performed using MUSCLE with default settings and displayed using BioEdit (74, 75). AlphaFold3 was used to predict all structures and a rendering for DsbA and DsbB interaction (50). Tsp structures were rendered and annotated using PyMol 3 (76). TOPCONS was used to predict the existence of a TM domain in DsbA (77).

### Plasmid construction

The New England Biolabs (NEB) Hifi Cloning System was harnessed to create constructs for *E. coli* and chlamydial transformation. The NEBuilder assembly tool or CloneManager were employed to design primers with vector overlap. For chlamydial vector construction, purified Ctr genomic DNA was used as a template to amplify the *dsbAB* operon Phusion DNA polymerase (Thermo). The roGFP2 cassette was PCR-amplified from a gBlock. P_Nm_ was amplified using stock plasmid pBOMBmC containing the sequence as a template. *dsbA, dsbB,* or *dsbAB* genes were cloned in frame of a plasmid-encoded 6xHis tag. An *ssrA_VAA* or *ssrA_VDD* was added to the C-terminal end of GFP. The Tsp SS was fused to the N-terminus of GFP. Once assembled, the product was ligated into the respective vector and was transformed into DH10ß *E. coli* (NEB) for expansion. Colonies were verified by colony PCR in some cases. Otherwise, the isolated plasmid was verified by restriction enzyme digest and sent off to be sequenced before transformation into Ctr serovar L2 (-pL2). The overexpression strains utilized the pBOMBLv2 expression backbone encoding a 6xH tag on the vector backbone (pBOMBLTv2) (43). The pBOMBmC vector, a pBOMBL variant with a plasmid-encoded constitutive mCherry, was used to make the inducible GFP constructs. A pBOMBLv2 plasmid without GFP encoded on the backbone was used to clone the roGFP2 construct. Lastly, a pBOMBLv2 variant called pBOMBEv2 that contains P*tet* and Eribo was used to create the DsbAB overexpression construct with Tsp SS_GFP encoded on the backbone (78). A CRISPR interference approach using the pBOMBE12CRiav2 vector that encodes for an inducible catalytically dead Cas12 protein and a CRISPR RNA (crRNA) was engineered by our lab and was used to obtain the *dsbA* or *dsbB* knockdown (43, 51). A pBOMBE12CRiav2 vector containing an inducible catalytically dead Cas12 protein without a targeting crRNA was used as a control for our knockdown studies.

For *tsp* expression vector construction, purified Ctr L2 434/Bu genomic DNA was used as a template to amplify *tsp* using Phusion DNA polymerase (Thermo). The PCR-amplified *tsp* ORF without the secretion signal was cloned into pLATE52 (Thermo) to append an N-ter 6xHis tag or pLATE31 (Thermo) with the secretion signal to append a C-ter 6xHis tag. Cysteine to alanine (C106A, C186A, C252A) or serine to alanine (S455A) single or double point mutants were constructed using site-directed mutagenesis with the respective vectors. A gBlock was used to construct the no cysteine Tsp mutant ORF. NEBuilder assembled vectors were transformed into *E. coli* XL1 blue for expansion. Plasmids were purified using the GeneJET Plasmid MiniPrep Kit (ThermoFisher) and sequence verified using whole plasmid sequencing (PSOMAGEN). Sequence verified plasmids were transformed into *E. coli* BL21(DE3) or C43(DE3) for protein production.

### Chlamydial transformation

Prior to Ctr transformation, a 6-well plate was seeded with low passage McCoy cells. Two wells of the 6-well plate were utilized per plasmid transformation. 10^6^ Ctr L2 EBs that lacked the endogenous plasmid (-pL2; ATCC 25667R) were resuspended in 50 µL of CaCl_2_. Then, ∼2 μg of plasmid was added to the EBs and incubated at room temperature (RT) for 30 minutes. McCoy cells were rinsed with Hanks balanced salt solution (HBSS). The transformation mixture was diluted with 1 mL of HBSS and added dropwise to one well of the 6-well plate containing 1 mL of HBSS. The cells were centrifuged at 400x g for 15 minutes at RT and were incubated at 37 ℃ for 15 minutes. After incubation, the inoculum was replaced with DMEM/10% FBS and 10 µg/mL gentamycin. At 8 hpi, the DMEM was removed and replaced by DMEM/10%FBS containing 1 μg/mL of cycloheximide and 500 µg/mL of spectinomycin or 1-2 U/mL of penicillin G depending on the plasmid-encoded antibiotic resistance cassette. Cells were monitored and passaged every 48 hours until a population of GFP positive or mCherry positive antibiotic-resistant inclusions was observed. The transformants were then harvested and frozen at -80 ℃ in a solution of sucrose-phosphate (2SP). Samples were titrated to calculate the multiplicity of infection (MOI) and tested for induction. If the test of induction was successful, then the plasmid was isolated from the Ctr strain to verify its sequence again.

### Immunofluorescence (IF) imaging of Ctr

McCoy cells were infected with Ctr strains that were generated to overexpress or knockdown the *dsbAB* operon and express various GFP isoforms. Following infection, DMEM/10% FBS/10 µg/mL gentamicin containing 1 μg/mL of cycloheximide and 500 µg/mL of spectinomycin or 1 U/mL penicillin G was maintained. For overexpression of the Dsb or GFP isoforms, 20 nM anhydrotetracycline (aTc) was used to induce samples at 16 hpi. To test whether Tsp SS_GFP expression impacted Ctr development, 20 nM aTc was added at the time of infection. To induce knockdown, 5 nM aTc and 0.5 mM theophylline were added at 4 hpi. At the desired timepoint, coverslips were fixed with a formaldehyde-glutaraldehyde solution followed by methanol to maintain GFP and/or mCherry fluorescence. In the case that GFP fluorescence did not need to be intact, methanol alone was used to fix cells. Coverslips were stained with primary antibodies such as goat anti-Ctr major outer membrane protein (MOMP; Meridian Biosciences, Memphis, TN) and rabbit anti-6xHis (Abcam; Cambridge, MA) for overexpression studies or mouse anti-dCas12 (Millipore-Sigma) for knockdown studies, and/or sheep anti-IncA (custom antibody prepared by Serum Diagnostica GmbH, Heidesee, Germany). DNA was labeled with DAPI (Invitrogen). Alexa-conjugated donkey secondary antibodies were used against the goat, rabbit, mouse, and sheep primary antibodies (Invitrogen). Coverslips were then mounted on glass slides using ProLong Glass mounting media (Invitrogen). Images were acquired from a 100x objective with oil on a Zeiss AxioImager Z.2 equipped with Apotome.2 optical sectioning hardware and X-Cite Series 120PC illumination lamp using a 2MP Axiocam 506 monochrome camera. For live imaging, the coverslip was rinsed with PBS and directly flipped over onto a slide.

### Labeling and quantifying peptidoglycan following DsbAB overexpression

McCoy cells were infected with the DsbAB_6xH overexpression strain, incubated with DMEM/10% FBS/10 µg/mL gentamycin containing 1 μg/mL cycloheximide and 500 µg/mL spectinomycin, and 20 nM aTc was used to induce overexpression at 16 hpi. At 18 hpi, EDA-DA, a peptidoglycan (PG) precursor, was added to the cells. Coverslips were fixed at 24 hpi with methanol and permeabilized with 0.5% Trition X-100 for 10 minutes at RT. Samples were blocked with 3% BSA in PBS for 1 hour at RT. The Click-iT cocktail was prepared according to the manufacturer’s instructions using the Azide-488 molecule and added to the cells for 30 minutes at RT. Cells were rinsed 4 times with 3% BSA in PBS for 5 minutes each. Cells were stained with primary rabbit anti-6xH and secondary donkey anti-rabbit Alexa-594. DAPI was used to label DNA. Coverslips were then mounted on glass slides using ProLong Glass mounting media (Invitrogen). Images were taken as stated above, and the PG channel for all replicates stayed at the same exposure time. PG was quantified using the FIJI is Just ImageJ program. A Region of Interest (ROI) was drawn around the periphery of the inclusion, and the Raw Integrated Density for the PG channel was measured and normalized to the measured inclusion area. 120 inclusions were quantified for 3 biological replicates.

### RNA-Fluorescence In Situ Hybridization (FISH) with the Tsp SS_GFP strain

24 hours prior to infection, McCoy cells were plated in a 24-well plate with coverslips. Cells were infected with Ctr transformed with the Tsp SS_GFP plasmid at an MOI of 0.3 and incubated with standard media containing antibiotics. Samples were induced with 20 nM aTc at 16 hpi. At 20 and 28 hpi, cells were fixed with a formaldehyde-glutaraldehyde solution followed by methanol permeabilization to maintain GFP fluorescence. Samples were pre-hybridized in warm probe hybridization buffer at 37 ℃ for 30 minutes. The pre-hybridization buffer was removed and replaced with a buffer containing probes and warm probe hybridization buffer to be incubated with cells overnight at 37 ℃. Samples were washed with warm probe wash buffer at 37 ℃ for 15 minutes then 5X SSCT at RT for 5 minutes. Each wash was performed for a total of three times. Pre-amplification buffer was added to samples at RT for 30 minutes. During this time, harpins were prepared by heating them at 95 ℃ for 90 seconds, allowing them to cool to RT for 30 minutes, and adding them to amplification buffer. This master mix was then added to the coverslips to incubate in the dark at RT overnight. 5X SSCT buffer was used to wash the samples at RT five times. The first, second, and fifth wash steps occurred for 5 minutes each and the third and fourth wash steps occurred for 30 minutes. DNA was labeled with DAPI (Invitrogen). Coverslips were then mounted on glass slides using ProLong Glass mounting media (Invitrogen). Images were acquired with a 100x objective with oil on a Zeiss AxioImager Z.2 equipped with Apotome.2 optical sectioning hardware and X-Cite Series 120PC illumination lamp using a 2MP Axiocam 506 monochrome camera. FIJI was used to quantify colocalization using the 8-bit gray image. A Region of Interest (ROI) was drawn around the periphery of a single inclusion and the Just Another Colocalization Plugin (JACoP) was used to calculate the Pearson’s Coefficient (79, 80). Data were plotted on a scale of 0, indicating random colocalization, to 1, indicating perfect colocalization. 117 inclusions from 3 biological replicates were quantified for colocalization per condition.

### Quantification of IF and live images using FIJI

To quantify inclusion size, DsbAB_6xH overexpression samples were fixed at 40 hpi, stained with sheep anti-IncA and donkey anti-sheep antibodies to demarcate the inclusion bounds, and imaged as stated above. FIJI was used to draw a Region of Interest (ROI) around the periphery of a single inclusion and to measure the area. 145 inclusions per condition were quantified from a total of 4 biological replicates.

To quantify organism-level GFP, mCherry, or roGFP2 fluorescence, live images were taken as stated above at 20 and 28 hpi, keeping the exposure time constant for both timepoints. In the case of the roGFP2 imaging, the exposure time for the roGFP2 and GFP channels were both set at 1000 ms. Images were imported to FIJI and zoomed to clearly see individual organism boundaries. ROIs were drawn around individual organisms if clear boundaries were visible. For the Tsp SS_GFP sample, ROIs were only drawn for organisms where the periplasmic GFP localization was in focus and distinct. For samples with multiple channels being measured, the same ROI was used for an organism. For samples with mCherry as a control, ROIs were drawn on the RFP channel, and the same ROI was transferred to the GFP channel and used for quantification. For roGFP2 samples, the ROI was always drawn on the GFP channel and transferred to the roGFP2 channel for measurement due to the roGFP2 channel being dim. The line tool was used to draw a line through the center starting at one end of the organism and going to the other end of the organism to measure the diameter. RBs and EBs were separated based on their recognized sizes of ∼1 µm and ∼0.3 µm, respectively (31). Thus, any organism 0.8 µm and above was categorized as an RB and any organism 0.799 µm and below was categorized as an EB, assuming large intermediate body (IB) organisms would be classified in the RB grouping and smaller IB organisms would be classified in the EB grouping. GFP or mCherry raw integrated density were normalized to diameter and plotted. roGFP2 raw integrated density was divided by GFP raw integrated density and then normalized to diameter and plotted. All the organisms in one inclusion meeting our previously described standards were quantified. For 3 replicates of the Tsp SS_GFP samples, a total of 53 inclusions at 20 hpi and 32 inclusions at 28 hpi were quantified. For the cytosolic GFP samples, a total of 20 inclusions over 3 replicates were counted at each timepoint. More inclusions were counted for the Tsp SS_GFP samples versus the cytosolic GFP samples for robustness. For the roGFP2 samples, 24 inclusions were quantified for 3 replicates.

Live images were taken of SS_GFP following overexpression of DsbAB_6xH at 24 hpi. DsbAB_6xH was induced at 20 hpi with either 2 or 10 nM aTc and 0.5 mM theophylline. In parallel, a coverslip was fixed with a formaldehyde-glutaraldehyde solution, stained with rabbit anti-6xHis (Abcam; Cambridge, MA), donkey anti-rabbit Alexa-594 secondary antibody, and DAPI (Invitrogen). The coverslip was mounted on a glass slide using ProLong Glass mounting media (Invitrogen) and imaged as described above to confirm the expression of the DsbB_6xH. Live images were taken as stated above, maintaining the exposure time between different samples. To quantify SS_GFP fluorescence, images were imported to FIJI and ROIs were drawn around the periphery of the inclusion to measure the raw integrated density of the SS_GFP and the area of the inclusion. We categorized the organisms within each inclusion displaying periplasmic versus cytoplasmic fluorescence and plotted these data in respective graphs. From 3 biological replicates, a total of 24 inclusions per induced condition and 48 inclusions for the uninduced condition were quantified.

### Inclusion Forming Unit (IFU) assay

McCoy cells were infected with Ctr strains and incubated with media containing antibiotics as stated above. Induction conditions were performed as previously mentioned. At 24 or 40 hpi, three wells of a 24-well plate were scraped in 250 µL of 2SP, pooled, vortexed with three 1-mm glass beads, and frozen at -80 ℃. To titer the secondary infection, IFU samples were thawed, vortexed again, serially diluted in 2SP buffer, and used to infect a new monolayer of McCoy cells. At 24 hpi, the secondary infection was fixed with a formaldehyde-glutaraldehyde mix then permeabilized using methanol to preserve plasmid-expressed GFP. In the case that plasmid-expressed GFP was not present, cells were methanol fixed and primary goat anti-Ctr MOMP followed by donkey anti-goat antibodies were used to label inclusions. Inclusions per field of view were systematically counted. Data were plotted on a log scale and presented as a percent of the uninduced sample.

### Isolation of genomic DNA and qPCR readouts

At the indicated timepoints, genomic DNA (gDNA) was collected from infected McCoy cells at MOI of 0.3 in a 6-well plate. DMEM/10% FBS/10 µg/mL gentamicin containing 1 μg/mL cycloheximide and 500 µg/mL spectinomycin. Cells were trypsinized at 37 ℃, collected in PBS, and centrifuged at 400 xg for 5 minutes at 4 ℃. The pellet was resuspended in 500 µL PBS, which was split between two tubes of 250 µL volumes, and frozen at -80 ℃. Samples were freeze-thawed three times and processed using the Qiagen DNeasy kit. gDNA concentrations were measured on a Nanodrop spectrophotometer, and samples were diluted to 5 ng/µL. A master mix was created using gene-specific primers, SYBR green, and nuclease-free water, which was added into wells of a 96-well optical plate containing 5 µL of the diluted gDNA. Samples were analyzed in triplicate. Blank wells of the master mix alone were prepared in duplicate as no template controls. The plate was analyzed on a QuantStudio 3 thermal cycler with standard amplification conditions followed by a melting curve analysis. A standard curve was created using WT Ctr L2 gDNA. Samples were normalized as a ratio of cDNA to gDNA and plotted on a log scale. Replication rate was calculated by multiplying data points by 888,676 (number of chromosomal copies per 1 ng DNA) and normalizing samples to the 16 hpi timepoint prior to plotting genome copy number on a log scale.

### Isolation of RNA and generation of cDNA

McCoy or HEp2 cells in a 6-well plate were infected and DMEM/10% FBS/10 µg/mL gentamycin containing 1 μg/mL cycloheximide and 500 µg/mL spectinomycin. 1 mL TRIzol (Invitrogen) was used to collect RNA at the indicated timepoint. Then, 200 µL chloroform was added to extract the RNA. The tubes were thoroughly shaken then allowed to phase separate for a total of three times. The samples were centrifuged at 3000xg for 5 minutes at 4℃. 500 µL of the aqueous layer was extracted without disturbance and added to 500 µL isopropanol to precipitate at -80 ℃. The precipitated RNA samples were processed and treated with DNase to eliminate contaminating DNA (DNeasy kit; Ambion). 1 µg of the DNase-treated RNA was used to generate cDNA with SuperScript III (Invitrogen) reverse transcriptase according to the manufacturer’s instructions. To assess if the DNase treatment was successful, no reverse transcriptase was added (i.e., no RT) to a set of samples in parallel. After the reaction was complete, samples were diluted with 200 µL nuclease-free water then aliquoted to avoid freeze-thawing. 5µL of cDNA per well was loaded in a qPCR plate with a master mix of gene-specific primers, SYBR green, and nuclease-free water. Three wells were measured for each sample as internal replicates. Blank wells and no RT samples were assessed as a control for DNA contamination. A standard curve was generated using WT Ctr L2 gDNA. In the case of measuring *dCas12* transcripts, a standard curve was generated using pBOMBE12CRiav2 plasmid DNA. The qPCR plate was analyzed on a QuantStudio 3 thermal cycler with standard amplification conditions followed by a melting curve analysis as noted above for DNA quantification. Primers against *dsbA*, *dsbB*, *dsbD*, *dsbH*, *dsbJ*, *euo*, *clpP2*, *omcB*, and *dCas12* genes were used to quantify their transcript levels using qPCR. The ratio of cDNA to gDNA was calculated and plotted on a log scale.

### Measuring the transcriptional profile of *dsbA* and *dsbB* during the course of a Ctr developmental cycle

Prior to experimentation, HEp2 cells were seeded in a 6-well plate. Cells were infected with WT Ctr L2 and incubated with DMEM/10% FBS/10 µg/mL gentamicin containing 1 µg/mL cycloheximide. RNA and gDNA were collected following the protocols stated above at TOI, 1, 3, 10, 14, 24, and 40 hpi. Primers against *dsbA*, *dsbB*, *euo*, *clpP2*, *omcB*, and *16S rRNA* genes were used to quantify their transcript levels using qPCR. The ratio of cDNA to *16S rRNA* was calculated and plotted on a log scale.

### Western blot to quantify induced GFP or HctB protein levels

McCoy cells were seeded in a 6-well plate with coverslips prior to infection at an MOI of 1. Appropriate selection antibiotics and cycloheximide at concentrations stated previously were maintained in the media throughout the experiment. At 16 hpi, 20 nM aTc was used to induce DsbAB_6xH overexpression. At 40 hpi, protein lysate was harvested with a buffer containing 8 M urea, 0.1 % SDS, 2.5% beta-mercaptoethanol (BME), 10 mM Tris, and nuclease added before use. For inducing GFP, 20 nM aTc was used to induce respective wells at 16 hpi. At 20 and 28 hpi, protein lysate was harvested with the urea lysis buffer. Protein concentration was determined using the EZQ protein assay kit according to the manufacturer’s instructions (Thermo Fisher Scientific). Then, 30 µg protein was mixed with 4X sample buffer containing BME and loaded on a gel for SDS-PAGE. Protein was subjected to a polyvinylidene difluoride (PVDF) membrane for western blot. The PVDF was stained with primary antibodies rabbit anti-GFP (GenScript) or rabbit anti-HctB and goat anti-MOMP in 5% milk in PBS plus tween. Donkey anti-goat 680 and donkey anti-rabbit 800 secondary antibodies (LI-COR Biosciences; Lincoln, NE) were used. FIJI was used to draw an ROI around GFP and MOMP bands in the induced wells. Data were plotted as a ration of GFP or HctB to MOMP.

### Purification of Recombinant Tsp and Prc

Tsp and *E. coli* Prc were purified based on Swoboda et al (36). Briefly, cultures containing 500 mL of 2xYT medium were shaken at 37°C until an OD_600nm_ of 0.8 to 1.0 and acclimated to room temperature for 10 minutes. Cultures were then induced with 1 mM IPTG and shaken at room temperature for 16 hours followed by harvesting through serial centrifugation and storage in Tsp lysis buffer (50 mM Na_2_HPO_4_ [pH 8.0], 500 mM NaCl, 20 mM imidazole, 5% glycerol (v/v), ddH_2_O) at -80°C until purification. Pellets were lysed using sonication and debris pelleted for 20 minutes at 13,000g, 4°C. The supernatant was filter sterilized (0.45 µm filter) and incubated with HisPur Cobalt Resin (ThermoFisher) for one hour while rotating end-over-end. Proteins were eluted using a Tsp lysis buffer modified with 500 mM imidazole. Tsp or Prc elutions were pooled into Amicon centrifugal concentration devices (Millipore), exchanged into Amicon1 buffer (20 mM Tris-base [pH 7.4], 50 mM NaCl, 0.5 mM EDTA, 1 mM DTT, ddH_2_O) and subsequently underwent four exchanges into Tsp storage buffer (20 mM Tris-base [pH 7.4], 150 mM NaCl, ddH_2_O). Proteins were quantified using the Bradford Assay (BioRad). Protein purity was confirmed by separating samples on 10% SDS-PAGE gels with Coomassie brilliant blue staining or transferred to nitrocellulose for western blotting. Samples were stored at 4°C.

### Tsp Western Blots

Proteins were resolved on 10% SDS-PAGE gels and then transferred to nitrocellulose membranes followed by blocking in mTBS (20 mM Tris [pH 7.5], 500 mM NaCl, 5% powdered milk [w/v]). After blocking, blots were incubated with either a mouse anti-6xHis-antibody (1:1,000, His.H8, Millipore 05-949), a custom rabbit antibody targeting an N-terminal epitope of Tsp (EPLRRQDVRKTVDKLVEH, 1:200, ThermoFisher Scientific), or a custom rabbit antibody targeting a C-terminal epitope of Tsp (KKTNKQDRSDGSNDLQ, 1:200, ThermoFisher Scientific) diluted in mTBS at 4°C overnight with rocking. After probing, membranes were washed with 0.05% tween TBS (TTBS) prior to incubation with secondary antibodies (Goat anti-mouse IgG-HRP, 1:1000 or Goat anti-rabbit IgG-HRP, 1:2000) diluted in mTBS for one hour at room temperature. Blots were then washed with TTBS and TBS before addition of chemiluminescent HRP substrate (Millipore). Blots were imaged using a ChemiDoc MP Imaging System (BioRad) using ImageLab software (BioRad).

### Casein Degradation Assay

Tsp and Prc qualitative casein activity assays were conducted in Tsp protease buffer (50 mM Tris-Base [pH 8.0], 150 mM NaCl, ddH_2_O) at a temperature of 37°C. Reaction master mixes were designed for each derived timepoint to include 1 µg Tsp or Prc and 3 µg casein. Standard digestions saw the addition of substrate to protease buffer prior to the addition of Tsp/Prc to begin the reaction. Digestions under oxidative stress had Tsp/Prc incubated with 50 mM H_2_O_2_ for 5 minutes prior to its addition to the reaction. At appropriate times, 20 µL of the reaction was transferred to an Eppendorf tube containing 5 µL 6X Laemmli buffer with BME and was promptly heated at 90°C for 2 minutes before storage on ice. Samples were resolved on 12% SDS-PAGE gels and visualized using Coomassie brilliant blue staining.

### FITC-Casein Degradation Assay

Duplicate 100 µL reactions consisting of Tsp protease buffer (50 mM Tris-base [pH 8.0], 150 mM NaCl, dH_2_O), 1 µM Tsp WT or Tsp cysteine mutants, and 20 µM FITC-casein (Sigma-Aldrich, C0528) were loaded into a black 96-well plate. The plate was incubated at 37°C for five minutes prior to beginning measurements, which were taken on a Synergy H1 Microplate Reader (BioTek) with Gen5 software (Agilent BioTek) with readings every 3 minutes for 3 hours (37°C, λ_ex_=490 nm, λ_em_=525 nm). Data were processed using GraphPad PRISM 10 software.

## Acknowledgements

This work was supported in part by National Institutes of Health awards to SPO (NIGMS: R35GM151971) and SPO/DJF (NIAID: R21AI171228) and by university start-up funds. We thank Dr. Ted Hackstadt (NIAID, Rocky Mountain Laboratories, Hamilton, MT) for the anti-HctB antibody, Dr. Vandana Singh for generating the roGFP2 strain as well as her imaging assistance with the strain, Haley Knowles for sharing her expertise on the colocalization studies, inclusion size quantification, and measurement of GFP/mCherry/roGFP2 fluorescence, and the Rucks/Ouellette/Fisher lab members for their continual feedback on our studies.

---

**Figure S1:** mCherry fluorescence and GFP protein levels stay constant in RBs and EBs. (A) Quantification of mCherry Raw Integrated Density normalized to organism diameter from representative images shown in panel B of Fig 5. ****, *P<*0.0001; ns, not significant by ordinary one-way ANOVA. Organisms in inclusions from each sample were measured across three biological replicates. Numbers on the x-axis represent how many organisms were quantified per condition. (B) Western blot of GFP and MOMP in the SS_GFP, GFP_VAA, or GFP_VDD strains following induction at 16 hpi with 20 nM aTc. Protein samples were harvested at 20 and 28 hpi. Blot is representative of three biological replicates. (C) Quantification of the induced GFP levels from panel B. The y-axis is displayed as the ratio of GFP to MOMP. ns, not significant by ordinary one-way ANOVA. Data are representative of three biological replicates.

**Figure S2:** *hctB* and *dsbA* are not detectable at 20 hpi using RNA-FISH. (A and B) Representative images of the SS_GFP strain induced at 16 hpi with 20 nM anhydrotetracycline (aTc) and fixed at 20 hpi. RNA-FISH was performed to label *hctB* and *dsbA* (gray). GFP is shown in green and mCherry is shown in red. DAPI was used to label DNA (blue). Scale bars = 10 µm. Images were captured using a Zeiss AxioImager Z.2 with Apotome2 at x100 magnification.

**Figure S3:** Analysis of chlamydial DsbA and DsbB enzymes. (A) Transcripts of *dsbA*, *dsbB*, *euo*, *clpP2*, and *omcB* normalized to *16S rRNA* over the developmental cycle. (B) Multiple sequence alignment of Ct_DsbA and Ct_DsbB and the homologs of other Gram-negative bacteria. Ctr_D, *Chlamydia trachomatis D;* Ctb_L2/434/Bu, *Chlamydia trachomatis L2/434/Bu;* Cpn, *Chlamydia pneumoniae*; Ec, *Escherichia coli*; Pa, *Pseudomonas aeruginosa*; Ype, *Yersinia pestis*. Clustal Omega with default settings was used to perform the alignment, which was presented using Jalview Version 2. Alignment was labeled with shades of blue indicating percent identity or as indicated in the key below the alignment. (C) TOPCONS prediction of a transmembrane (TM) domain in DsbA. (D) AlphaFold rendering of DsbA and DsbB interaction. Dark blue indicates a high confidence of above 90 for a particular residue, light blue indicates confidence from 70-90, yellow indicates low confidence from 50-70, and orange equals very low confidence below 50. The red residues indicate the redox active motif of DsbB.

**Figure S4:** DsbAB_6xH overexpression causes a decrease in inclusion size. (A) Immunofluorescence (IF) of DsbAB_6xH overexpression induced at 16 hpi with 20 nM anhydrotetracycline (aTc) and aldehyde-fixed at 40h. Samples were stained for IncA (gray), 6xHis (red), and DAPI (blue). GFP constitutively expressed from the plasmid is shown in green. Scale bars = 10 µm. Images were captured using a Zeiss AxioImager Z.2 with Apotome2 at x100 magnification. (B) Quantification of inclusion size. The area of the inclusion was plotted on the y-axis. ****, *P<*0.0001 by an unpaired Welch’s t test. 145 inclusions were quantified from 3 biological replicates.

**Figure S5:** Inducing SS_GFP at the time of infection does not cause Ctr to exhibit developmental delays. (A) Representative images of the SS_GFP induced at the time of infection with 20 nM anhydrotetracycline (aTc) and imaged at 24 and 40 hpi. GFP is shown in green and mCherry is shown in red. DAPI was used to label DNA. Scale bars = 10 µm. Images were captured using a Zeiss AxioImager Z.2 with Apotome2 at x100 magnification. (B) Inclusion Forming Unit Assay (IFU) for the SS_GFP strain induced at time of infection with 20 nM aTc at 24 and 40h. IFUs were normalized to the uninduced samples and plotted on a log scale. ns, not significant by ordinary one-way ANOVA. Data represent three biological replicates.

**Figure S6:** Tsp contains cysteine residues not conserved outside of Chlamydiaceae. (A) Amino acid sequence alignment of Tsp and orthologs from *Chlamydia* and other Gram-negative bacteria. CtL2, *C. trachomatis* L2 424/Bu, A0A0H3MDM0; CtA, *C. trachomatis* A/HAR-13, A0A0H2X176; Cpn, *C. pneumoniae* TW-183, A0ABM5LCU2; Cps, *C. psittaci* 99DC5, A0ABP2X4C0; Par, *Parachlamydia acanthamoebae* UV7, F8KWB3; Ec, *Escherichia coli* K12, P23865; Lp, *Legionella pneumophila* Philadelphia 1, Q5ZY73. The alignment was performed on MUSCLE and visualized using BioEdit with a 60% identical/similarity cutoff. Gray shaded residues are similar, black shaded residues are identical. Cysteine residues are shaded in yellow and catalytic residues are shaded in magenta. Colored bars highlight domains: Secretion peptide in pink, N-terminal domain in blue, PDZ domain in green, C-terminal domain in red, and DUF in orange. The location of epitopes used for antibody production are identified with gray bars. (B) The published crystal structure of Tsp (4QL6, S455A) colored by domain (see [A]) lacking the secretion peptide and substrate binding PDZ domain. Cysteines 106 and 186 are labeled in yellow, the catalytic triad residues are in magenta. (C) AlphaFold prediction of the Tsp structure highlighting regions absent from the crystal structure owing to disorder. The pTM score was 0.87 for this predicted structure. (D) AlphaFold Tsp structure prediction of Tsp colored by domain and including the third conserved cysteine (252) in the PDZ domain absent in the crystal structure (B). (E) AlphaFold prediction of the structure of the Cys to Ala substituted Tsp. The pTM score was 0.89 for this predicted structure. Images in C, D, and E were rendered on PyMol and do not include the signal peptide.

**Figure S7:** Tsp single and double cysteine to alanine mutants are still functional. The model substrate casein was incubated with WT Tsp or the panel of single (A) and double (B) cysteine to alanine Tsp mutants. Reactions were incubated for two hours, and proteins were resolved on 12% SDS-PAGE followed by visualization with Coomassie brilliant blue staining. Images are representative of at least three experimental replicates involving two separate protein purifications. Contrast of each image was uniformly adjusted by +40%. Protein size markers are shown to the left of each gel in kDa. Expected sizes for full length proteins are 70 kDa Tsp and 25 kDa casein.

